# ReCITE-EC: Multi-view reaction retrieval and substructure learning for traceable enzyme class prediction from chemical reactions

**DOI:** 10.64898/2026.12.27.776963

**Authors:** Yunjiang Duan, Yiming Shi, Yilei Han, Guoqiang Jiang, Zheng Liu, Diannan Lu

**Author notes:** These authors contributed equally: Yunjiang Duan, Yiming Shi.

## Abstract

Accurately identifying an enzyme capable of catalyzing a target transformation remains a key challenge for constructing a cell factory for the green synthesis of chemicals. This task is commonly formulated as predicting Enzyme Commission (EC) numbers directly from chemical reactions. However, existing predictors either lose sensitivity on substrates carrying non-natural substituents or act as black-box classifiers without verifiable chemical evidence. Here, we present ReCITE-EC, a dual-branch framework built on 130,369 curated records from seven databases. By combining multi-view reaction retrieval with bounded substructure learning, ReCITE-EC accommodates modified scaffolds and anchors each third-level EC prediction to a reference reaction and its native fourth-level entry where annotated. On a multi-source benchmark, ReCITE-EC achieves 94.16% top-1 accuracy and distinguishes enzymatic from organic reactions with 98.70% accuracy. Evaluations on biocatalytic cascades and a chemoenzymatic route demonstrate that ReCITE-EC generalizes from principal reactants and products to unseen pharmaceutical intermediates for retrosynthetic planning.

## Introduction

With the advancement of protein engineering and synthetic biology, biocatalysis has emerged as a practical strategy for synthesizing pharmaceuticals, agrochemicals, and fine chemicals^1–5^. Designing multi-enzyme cascades or replacing chemical steps with biocatalysts requires first evaluating whether a target transformation is amenable to enzymatic catalysis and then identifying the enzyme family capable of catalyzing it^6–10^. Protein-centered annotation tools such as CLEAN and GraphEC infer catalytic functions from amino acid sequences or three-dimensional structures^11,12^. In contrast, reaction-driven enzyme discovery begins solely from reactant and product structures before any candidate protein is selected. Mapping target chemical reactions to catalytic functions narrows vast sequence databases to experimentally testable enzyme families and provides a direct starting point for enzyme screening and pathway construction^7–10^.

The Enzyme Commission (EC) classification system links chemical transformations to protein databases through a four-part hierarchical code^13^. Specifically, third-level sub-subclasses (EC3) group enzymes by reaction type and cofactor or acceptor specificity, and fourth-level entries (EC4) identify individual substrate-specific entries within each sub-subclass. However, predicting EC classes directly from chemical reactions presents distinct challenges. Small bond changes at a reactive site can assign a transformation to a different primary enzyme class, but enzymes sharing the same EC3 sub-subclass often accept synthetic substrates with very different peripheral scaffolds^9,10^. In addition, non-natural pharmaceutical intermediates rarely have exact EC4 entries in public databases. Therefore, practical route planning relies on identifying the mechanistic EC3 class and tracing it to the closest known reference reaction to guide enzyme selection and engineering.

Existing computational methods for reaction-based EC prediction generally fall into two categories: template similarity search and data-driven machine learning. Similarity-based approaches, such as EC-BLAST and searches using the differential reaction fingerprint (DRFP), transfer annotations from documented biochemical reactions by comparing bond changes, reactive-site neighborhoods, or circular substructure differences^14–18^. Template retrieval naturally grounds each prediction in an experimental reference reaction, but methods relying on a single fingerprint or heuristic rule often lose sensitivity when bulky non-natural substituents far from the reaction center reduce overall molecular similarity. Machine learning classifiers and multimodal encoders train supervised predictors on reaction fingerprints^19^ or learn latent representations from reaction SMILES, difference graphs, and paired protein–reaction datasets, as in BEC-Pred, CLAIRE, CLIPZyme, CREEP, GMSF, and EnzymeCAGE^7,8,20–23^. Continuous reaction embeddings improve generalization across diverse molecular scaffolds, but end-to-end classifiers reduce prediction to an opaque class score and can assign high-confidence EC labels even to conventional organic steps lacking biochemical precedent. Even when learned embeddings retrieve a nearest reference reaction, opaque latent distances obscure which specific chemical features drive a match. Without transparent multi-view evidence and an inspectable reference reaction behind a predicted EC number, chemists cannot verify before experimental screening whether a recommended enzyme family matches the intended bond change or tolerates non-natural functional groups.

Here, we present ReCITE-EC (Reaction Context and Interpretable Template Evidence for EC prediction), a dual-branch framework built on 130,369 curated records from seven databases that combines multi-view reaction retrieval with bounded substructure learning. ReCITE-EC first retrieves candidate biochemical templates through local reaction-center and global differential-fingerprint indices and scores each candidate across eight chemical similarity views. In parallel, a linear support vector machine (SVM) trained on direction-invariant chiral Morgan substructure counts refines class rankings within the template-supported EC3 candidate pool. Therefore, every predicted EC3 class is paired with a verifiable reference reaction, its finest native EC annotation, and decomposed similarity and reranking scores. Across three benchmarks and tenfold cross-validation ablations on 97,319 enzymatic reactions, ReCITE-EC outperforms similarity-search, reaction language model, and general-purpose large language model baselines while matching or exceeding multimodal encoders, and accurately separates enzymatic transformations from organic reactions. Furthermore, evaluations on multi-step biocatalytic cascades for islatravir and (*R*)-acetoin and a chemoenzymatic route to (*R*)-2-(3,5-dimethoxyphenyl)propanoic acid demonstrate that ReCITE-EC generalizes from principal reactants and products to unseen pharmaceutical intermediates for retrosynthetic planning and enzyme discovery.

## Results

### Overview of the ReCITE-EC framework

We illustrate the ReCITE-EC framework in Fig. 1, where the model takes reactant and product SMILES strings with optional cofactors as input and outputs a ranked list of distinct third-level sub-subclasses (EC3). For each predicted EC3 class, ReCITE-EC also returns its top supporting native entry, the corresponding reference reaction, and a final ranking score (Fig. 1a). Throughout this work, each curated record in the reference library is referred to as a template because it retains standardized reaction structures, source repository tags, and native EC annotations. Template search alone preserves documented reaction precedents, but it often struggles to distinguish closely related enzyme families that receive similar match scores. By contrast, standalone classifiers capture dataset-wide substructure statistics, but they output opaque labels without verifiable biochemical support. To address both limitations, ReCITE-EC processes each query through two parallel branches that combine multi-view template retrieval over our curated seven-database library with bounded statistical reranking.

**Fig. 1.**
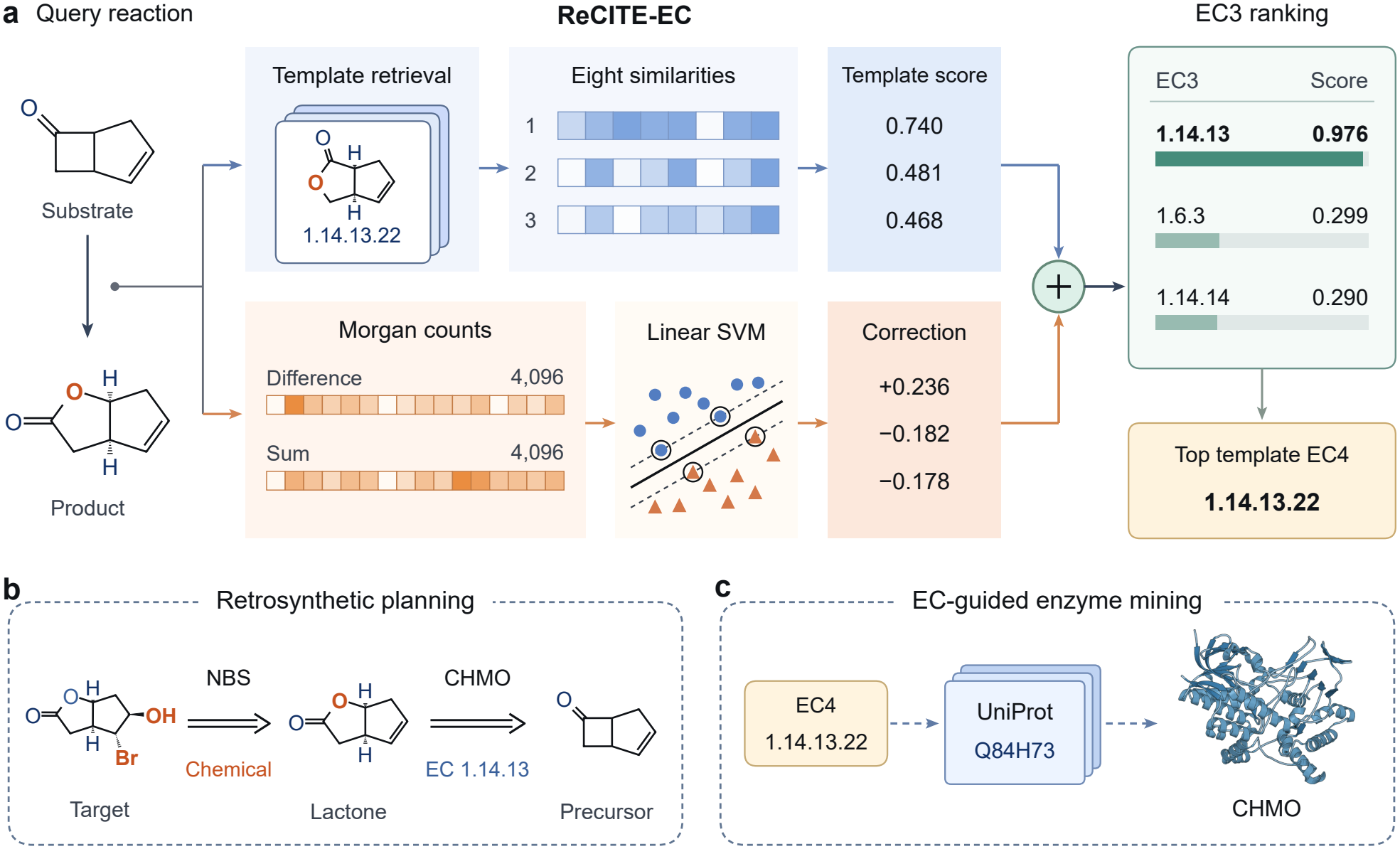
Overview of ReCITE-EC. **a**, Dual-branch architecture for predicting catalytic enzyme classes from chemical reactions, illustrated on an example Baeyer–Villiger oxidation showing principal organic structures. In the upper template branch, candidate reference reactions are retrieved through local reaction-center and differential-fingerprint indices and scored across eight chemical similarity views covering reaction centers, substructures, functional groups, bond changes, and stoichiometry (blue cells) to compute a template support score and select a traceable reference reaction. In parallel, the lower supervised branch encodes direction-invariant chiral Morgan substructure counts with difference and sum blocks (orange cells) into a linear support vector machine (SVM) to compute a bounded score adjustment and output ranked EC3 predictions together with their top supporting EC4 entry. **b**, Application to retrosynthetic route planning, in which candidate disconnections are scored in the forward synthetic direction to separate chemical steps from enzymatic steps and recommend candidate EC3 classes. NBS, *N*-bromosuccinimide; CHMO, cyclohexanone monooxygenase. **c**, Downstream EC-guided enzyme mining, in which the top supporting EC4 entry and reference reaction are used to query protein repositories such as UniProt^24^ for candidate catalytic sequences.

In the upper template branch, ReCITE-EC first standardizes the input reaction and applies curated SMARTS patterns to mask common inorganic species and nicotinamide cofactors so that the core organic scaffolds are preserved. Because bulky non-natural substituents can lower whole-molecule fingerprint similarity even when the reactive site is conserved, the model recalls candidate templates by merging nearest neighbors from a local reaction-center index and a masked DRFP index. Enzymatic specificity depends on both local bond rearrangements and overall reaction stoichiometry; therefore, each recalled candidate is scored across eight complementary chemical similarity views covering differential circular substructures, local reaction centers, substrate scaffolds, functional-group conversions, atom-pair topological differences, formed and broken bond types, physicochemical property shifts, and net elemental changes. The mean of these eight scores identifies the closest reference reaction for each class and defines its template support score. In parallel, because automated atom mapping can introduce errors on complex transformations, the lower supervised branch incorporates dataset-wide substructure regularities directly from unmapped reactions. Specifically, the query reaction is encoded into direction-invariant chiral Morgan count vectors that capture both net bond rearrangements and shared molecular scaffolds, and one-versus-rest linear SVMs compute a bounded score adjustment strictly within the template-supported EC3 pool. This bounded adjustment to the template support score sharpens discrimination among competing enzyme families and keeps every prediction anchored to a documented reference reaction (Methods).

Because ReCITE-EC outputs an unadjusted template support score alongside a ranked EC3 prediction and a verifiable reference reaction, it directly supports two synthesis-planning tasks that we evaluate in subsequent sections. First, in retrosynthetic planning for biocatalytic cascades or hybrid chemoenzymatic routes, candidate disconnections are scored step by step in the forward synthetic direction. Here, the template support score separates transformations suitable for enzymatic catalysis from steps requiring chemical reagents, and the final ranking score recommends candidate EC3 classes for the biological steps (Fig. 1b). Second, once a biocatalytic step is identified, its top supporting EC4 entry and reference reaction guide targeted sequence retrieval in protein repositories such as UniProt^24^ and allow chemists to compare the query intermediate against known substrates before experimental screening (Fig. 1c).

### Curated multi-source enzymatic reaction dataset

Publicly available enzymatic reaction databases differ substantially in their curation scope, cofactor notation, and balance between primary metabolic pathways and preparative biocatalysis^7,10,25^. As a result, models trained on a single database are often limited by coverage gaps. To build a comprehensive reference library with traceable provenance, we integrated seven public databases: ECREACT, CARE, EnzymeMap, MetaNetX, Rhea, BRENDA, and Reactome^7,10,25–29^. We standardized all reaction components, merged duplicate reaction–EC4 pairs, and retained all original source tags to obtain 130,369 distinct reaction–EC4 records across 108,906 unique canonical reactions (Fig. 2a and Supplementary Table 1). Among these sources, the synthesis-oriented collections ECREACT and CARE contributed the largest numbers of records. EnzymeMap and MetaNetX provided atom-balanced metabolic transformations, and Rhea, BRENDA, and Reactome added manually curated biochemical reaction, enzyme-function, and pathway annotations.

**Fig. 2.**
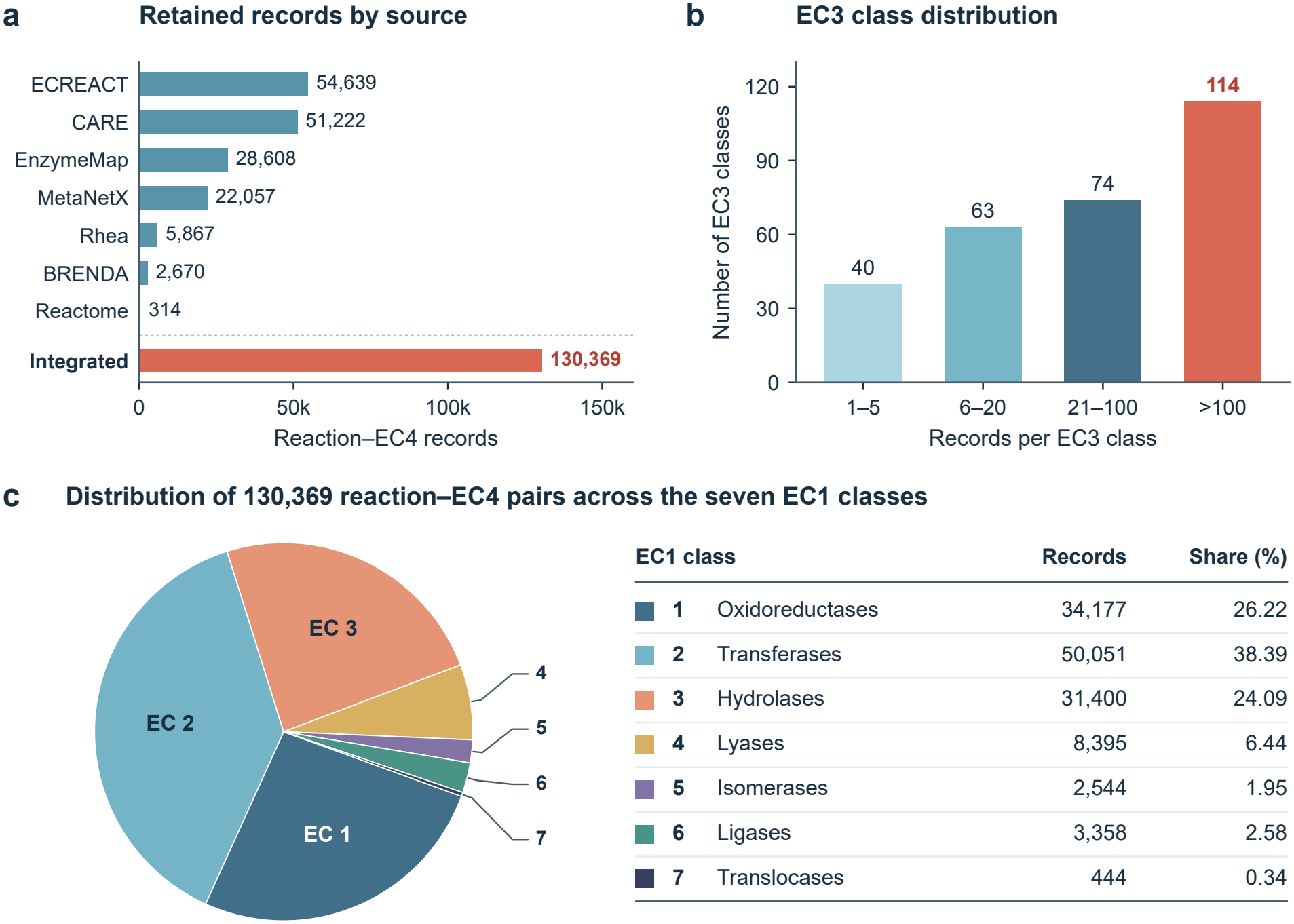
Composition and functional distribution of the integrated enzymatic reaction dataset. **a**, Number of canonical reaction–EC4 records retained from each of the seven public repositories and in their deduplicated union (*n* = 130, 369 pairs across 108, 906 unique reaction strings; records shared across repositories are counted once per source). **b**, Distribution of the 291 represented third-level EC3 sub-subclasses across four record-frequency intervals. **c**, Proportions and record counts of the 130,369 integrated reaction–EC4 pairs across the seven primary enzyme classes: EC 1, oxidoreductases; EC 2, transferases; EC 3, hydrolases; EC 4, lyases; EC 5, isomerases; EC 6, ligases; and EC 7, translocases.

The integrated dataset spans all seven primary enzyme classes, 77 subclasses, 291 sub-subclasses, and 7,267 fourth-level entries, but the number of records per class is highly imbalanced. At the EC3 level, record counts follow a steep long-tail distribution (Fig. 2b). More than one-third of the 291 represented EC3 classes contain 20 or fewer reactions and together make up less than 0.7% of the dataset. In contrast, the 114 classes with more than 100 reactions account for 96.45% of all records. A similar imbalance occurs at the primary class level (Fig. 2c). Transferases, oxidoreductases, and hydrolases together account for 88.69% of the dataset, and lyases, ligases, isomerases, and translocases make up the remaining 11.31%. Previous enzyme classification studies have shown that such class imbalance can bias standard classifiers toward abundant families and reduce retrieval recall on rare classes^7,11,20^. Therefore, we report class-balanced macro-recall alongside overall top-*k* accuracy in our benchmark evaluations.

### Benchmark performance and out-of-distribution generalization

We next evaluated ReCITE-EC across three separately fitted reaction-to-EC benchmarks that test complementary application scenarios (Supplementary Table 1). First, Integrated-5000 assesses multi-source prediction across all seven repositories by holding out 5,000 stratified test queries from 97,319 singly annotated reactions and retaining the remaining 92,319 reactions for training. Second, ECREACT-5419 adopts the deduplicated 5,419-query test split from BEC-Pred^20^ to enable a direct comparison on synthesis-oriented transformations. Third, CARE uses the official task 2 easy split of 393 test queries and 61,373 training records^7^ to evaluate performance on a standardized multimodal retrieval benchmark. To prevent data leakage, all template libraries and linear SVM classifiers were constructed strictly from each benchmark’s own training split. We compared ReCITE-EC against five baselines spanning four methodological paradigms: exhaustive single-fingerprint nearest-neighbor search with masked DRFP^17^, the pre-trained reaction language model BEC-Pred^20^, the multimodal protein–reaction encoders CREEP^7^ and CLIPZyme^22^, and the general-purpose reasoning large language model DeepSeek-V4.1-Flash.

ReCITE-EC achieved the highest top-1 EC3 accuracy on Integrated-5000 and ECREACT-5419 and matched the top multimodal baseline on CARE (Fig. 3a). On Integrated-5000, ReCITE-EC reached 94.16% accuracy and outperformed the second-best method CREEP at 87.92% by 6.24 percentage points (*P* = 1.97 *×* 10^*−*44^, two-sided exact McNemar test); its lead over BEC-Pred, masked DRFP, and CLIPZyme ranged from 10.06 to 19.22 percentage points. On ECREACT-5419, ReCITE-EC achieved 95.04% accuracy and significantly exceeded the BEC-Pred transformer trained on the same source database at 93.52% (*P* = 8.28 *×* 10^*−*7^), and it surpassed masked DRFP, CREEP, and CLIPZyme by more than 10 percentage points. On the smaller CARE benchmark, ReCITE-EC reached 86.01% accuracy; this result was comparable to CREEP at 86.51% (*P* = 0.875) and 8.14 to 16.54 percentage points above all remaining baselines. Biochemical repositories occasionally list reversible reactions in both forward and reverse directions. To rule out inflation from reverse-direction overlap, we performed a post hoc check that excluded test queries whose reverse reaction appeared in the training split; accuracy remained nearly unchanged on Integrated-5000 and ECREACT-5419, and ReCITE-EC retained a substantial margin over all non-CREEP baselines on CARE (Supplementary Table 1). A comparison across method families clarifies why these differences arise. Masked DRFP trailed by more than 10 percentage points on every benchmark because a single whole-molecule difference fingerprint conflates peripheral scaffold variations with reaction-center bond changes. Meanwhile, pre-trained neural baselines such as BEC-Pred and CREEP performed best on benchmarks aligned with their respective training corpora, namely ECREACT-5419 for BEC-Pred and CARE for CREEP, but lost accuracy when evaluated across benchmarks with different curation scopes and reaction formats. Zero-shot language models do not require benchmark-specific training, so we evaluated DeepSeek-V4.1-Flash with thinking mode enabled at high reasoning effort on the comprehensive Integrated-5000 benchmark. The model attained 69.62% top-1 accuracy. This result indicates that SMILES-level text reasoning alone struggles to separate closely related enzyme sub-subclasses without explicit molecular graph features and curated biochemical templates.

**Fig. 3.**
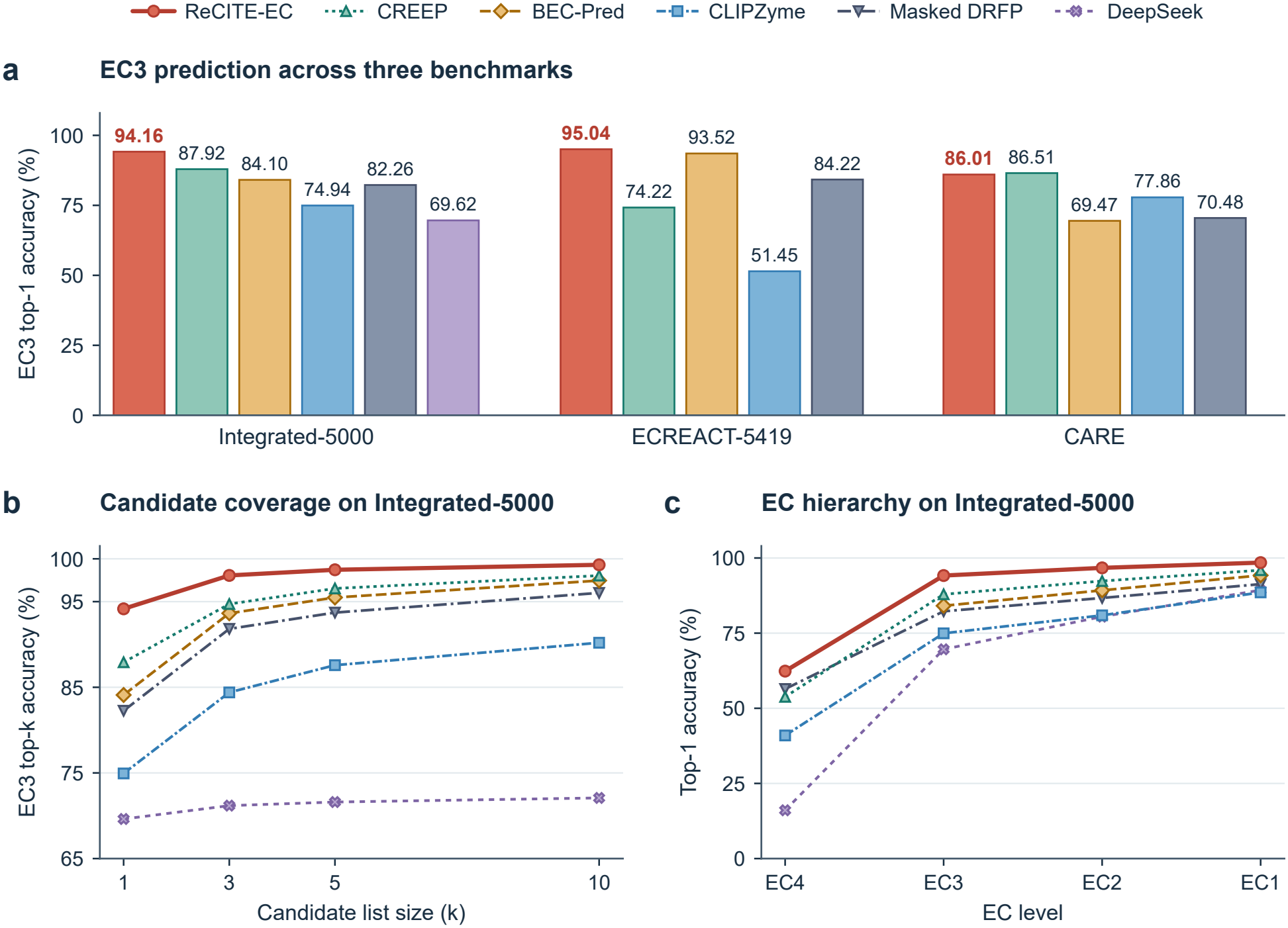
Benchmark evaluations of reaction-based EC prediction across datasets and hierarchy levels. **a**, Top-1 EC3 prediction accuracy on Integrated-5000 (*n* = 5, 000), ECREACT-5419 (*n* = 5, 419), and CARE (*n* = 393) for ReCITE-EC and five baseline methods: CREEP, BEC-Pred, CLIPZyme, exhaustive masked DRFP nearest-neighbor search, and DeepSeek-V4.1-Flash tested in high-effort thinking mode on Integrated-5000. **b**, Top-*k* EC3 accuracy across distinct candidate list sizes (*k* = 1, 3, 5, and 10) on Integrated-5000 (*n* = 5, 000). **c**, Hierarchical top-1 accuracy from first-level EC1 to fourth-level supporting EC4 on Integrated-5000 (*n* = 5, 000; BEC-Pred predicts up to EC3).

In practice, experimental enzyme screening evaluates a shortlist of candidate enzyme families instead of relying on a single top prediction. Accordingly, we examined top-*k* recall across candidate list sizes and across all four levels of the EC hierarchy (Fig. 3b,c and Supplementary Table 2). On Integrated-5000, ReCITE-EC achieved the highest accuracy at every candidate list size and every EC level, recovering the true EC3 class within the top 3 distinct predictions for 98.06% of queries and within the top 5 for 98.72%; top-5 recall likewise exceeded 98.3% on both ECREACT-5419 and CARE (Fig. 3b and Supplementary Table 2). Template aggregation into distinct EC3 classes proved essential for candidate prioritization. When unmerged native EC4 templates were ranked directly, multiple sibling entries from the same sub-subclass occupied top slots and cost 98 top-5 hits on Integrated-5000 (Supplementary Table 2). Class-balanced macro-recall across all represented EC3 test classes reached 81.84% on Integrated-5000, 70.73% on ECREACT-5419, and 83.23% on CARE, lower than overall top-1 accuracy owing to higher per-class error rates in data-scarce long-tail sub-subclasses. Across the four-level EC hierarchy on Integrated-5000, ReCITE-EC outperformed every baseline at all four levels (Fig. 3c). It achieved its largest lead of 6.24 percentage points at EC3 and reached 62.36% accuracy at the fourth-level supporting entry EC4; by comparison, masked DRFP and CREEP reached 56.42% and 53.80%. Notably, the ground-truth EC4 entry appeared within the top ten unmerged candidate entries for 60.63% of all top-1 EC4 misses and for 64.28% of misses in which the parent EC3 class was ranked first. Dual-channel retrieval thus recalls close substrate-level analogs reliably even when sibling EC4 entries remain difficult to order.

Real-world synthesis planning and database curation frequently encounter unfamiliar substrate scaffolds, external data sources, or arbitrary SMILES atom orderings, component orders, and reaction directions. To test robustness and define generalization boundaries under such shifts, we conducted two sets of stress tests across all 97,319 singly annotated reactions (Supplementary Table 4). The first set used structured out-of-distribution holdouts that removed entire reactant–product molecule sets, all records unique to the Rhea database, complete fourth-level EC4 entries, or complete third-level EC3 classes from training. The second set applied input perturbations to held-out queries through equivalent SMILES randomization, reactant-component reordering, or reaction-direction reversal. ReCITE-EC reached 95.01% top-1 EC3 accuracy when entire molecule sets were withheld and 95.15% when transferring across repositories to held-out Rhea reactions, and it exceeded masked DRFP by nearly 12 percentage points in both regimes. Predictions were also completely invariant to randomized SMILES strings and remained highly consistent under component reordering at 99.4% agreement and reaction reversal at 95.5% agreement. Even when complete EC4 entries were withheld from training, ReCITE-EC still recovered the parent EC3 class for 48.15% of queries by transferring mechanistic evidence from sibling entries within the same sub-subclass. By contrast, removing an entire EC3 sub-subclass from the reference library reduced top-1 accuracy to 0% since predictions are restricted strictly to template-represented classes. Overall, these stress tests demonstrate that ReCITE-EC generalizes reliably across unseen reactant–product combinations and novel EC4 transformations within documented catalytic mechanisms while restricting predictions strictly to classes supported by reference templates.

### Ablation analysis of multi-view representations and dual-branch design

To determine whether the eight chemical similarity views, two candidate retrieval channels, and two scoring branches each contribute non-redundant signal, we performed tenfold cross-validation ablations across all 97,319 singly annotated enzymatic reactions using identical fold partitions (Fig. 4 and Supplementary Table 3). Across the ten folds, the complete ReCITE-EC model achieved a mean top-1 EC3 accuracy of 95.82% *±* 0.18% and correctly classified 93,250 reactions.

**Fig. 4.**
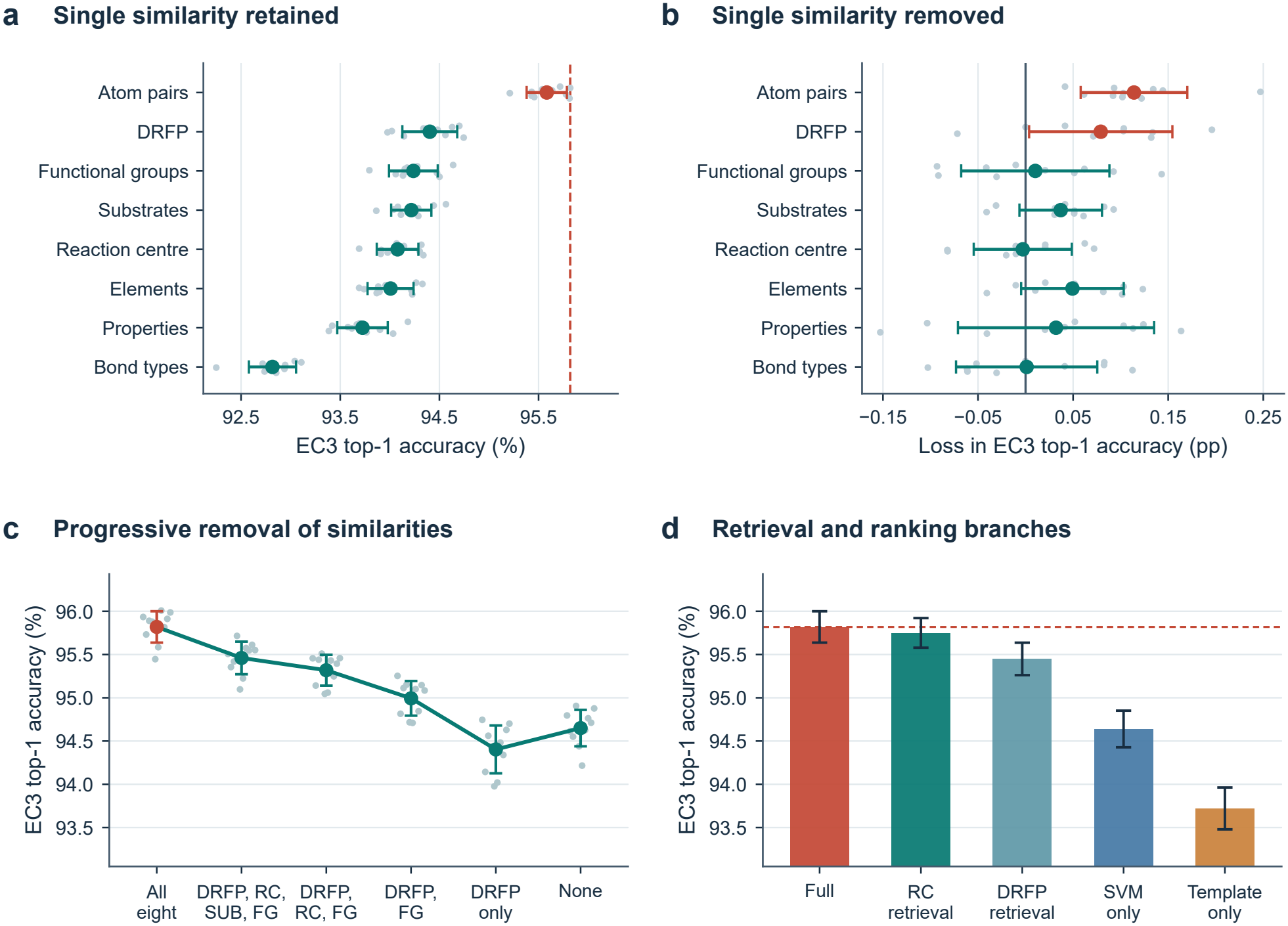
Tenfold cross-validation ablation of chemical views, retrieval channels, and scoring branches. All evaluations use identical tenfold partitions across *n* = 97, 319 singly annotated enzymatic reactions. In **a**–**c**, dual-channel candidate retrieval and linear SVM reranking remain active while template-scoring views are varied. **a**, Standalone top-1 EC3 accuracy when scoring recalled templates with each single similarity view individually; the dashed vertical line marks the complete eight-view model at 95.82%. **b**, Accuracy loss in percentage points under leave-one-out removal of each similarity view relative to the complete model. **c**, Progressive view-pruning trajectory from all eight views (All eight) to four views (DRFP, RC, SUB, FG), three views (DRFP, RC, FG), two views (DRFP, FG), DRFP only, and zero template similarity weight within the retrieved candidate pool (None); RC, reaction center; SUB, substrates; FG, functional groups. **d**, Module-level architectural ablations comparing the complete model (Full), single-channel candidate retrieval (RC retrieval and DRFP retrieval), global SVM classification without template retrieval (SVM only), and eight-view template scoring without SVM reranking (Template only). Markers, bars, and error bars indicate tenfold means *±* s.d. (*n* = 10 folds), with individual fold values overlaid as gray dots in **a**–**c**.

We first kept dual-channel retrieval and linear SVM reranking active and varied only the eight similarity views inside the template scorer (Fig. 4a–c). When templates were scored with a single view, atom-pair topological differences and DRFP produced the highest standalone accuracies at 95.58% and 94.40% (Fig. 4a). Functional-group, substrate-scaffold, reaction-center, elemental, and physicochemical views ranged from 94.24% down to 93.72%, and bond-type counts were lowest at 92.82%. Leave-one-out omissions followed the same hierarchy: dropping atom-pair differences or DRFP caused the largest accuracy losses of 0.114 and 0.079 percentage points, while omitting elemental counts, substrate scaffolds, physicochemical shifts, or functional groups led to smaller but consistent declines (Fig. 4b). Chemically, atom-pair differences track through-bond topological rearrangements across the molecular graph, and DRFP captures circular substructures formed or cleaved around reacting atoms. Coarse-grained descriptors such as bond-type counts, elemental changes, and bulk physicochemical shifts cannot distinguish regio- or chemoselective sub-subclasses on their own. However, when combined with fine-grained fingerprints, they act as global stoichiometric and electronic constraints that help resolve candidate templates with similar local fragments. Progressive view pruning from all eight views to four views, three views, two views, and DRFP alone steadily lowered accuracy from 95.82% to 95.46%, 95.32%, 94.99%, and 94.40% (Fig. 4c). Thus, the eight similarity views capture complementary chemical information across multiple structural scales.

We next moved from view-level scoring perturbations to module-level architectural ablations covering the retrieval indices and primary scoring branches (Fig. 4d). A comparison between leave-one-out view removal in Fig. 4b and retrieval-channel removal in Fig. 4d clarifies the distinct role of the local reaction center. Omission of reaction-center similarity from final eight-view scoring had negligible effect since atom-pair and DRFP views already measure structural overlap among recalled templates (Fig. 4b). By contrast, during initial library-wide recall, dropping the reaction-center index and relying solely on DRFP retrieval lowered accuracy to 95.45% and cost 360 correct predictions, while reaction-center retrieval alone reached 95.75% (Fig. 4d). When bulky non-natural substituents on synthetic intermediates depress whole-molecule fingerprint similarity, mechanistically relevant templates can miss a DRFP-only shortlist. A dedicated index over the isolated bond-change center ensures that matching catalytic mechanisms are recalled across distinct scaffolds before multi-view scoring.

Ablation of either primary scoring branch likewise confirmed clear synergy between template retrieval and supervised substructure learning (Fig. 4d). Multi-view template scoring without SVM reranking reduced accuracy to 93.72% and added 2,043 errors relative to the full model; conversely, a global linear SVM across all classes without template retrieval or similarity scoring yielded 94.64% and added 1,148 errors. Standalone template matching relies entirely on the single closest reference reaction and becomes fragile when competing sub-subclasses share similar mean scores or sparse local coverage. Meanwhile, a standalone global SVM scores all classes from aggregate substructure counts without checking whether an analogous biochemical reaction exists and can therefore introduce false positives from background scaffold correlations. Even so, both single-branch variants maintained high standalone accuracy above 93.7% across the ten folds. Specifically, the template branch alone benefits from pairing reaction-center indexing with eight-view similarity over our curated seven-database library, and the supervised branch alone benefits from training directly on unmapped chiral Morgan count differences and sums across the full multi-source collection. Together, these two representations allow ReCITE-EC to unite dataset-wide statistical regularities with explicit reaction-level evidence.

### Discrimination between enzymatic and organic reactions

Before assigning a specific EC number to a proposed synthetic step, chemists need to determine whether the transformation is amenable to enzymatic catalysis and how difficult it may be to develop. Although the linear SVMs in our supervised branch separate competing EC3 sub-subclasses effectively, they are trained exclusively on enzymatic reactions and can still respond to common functional groups in synthetic organic molecules. By contrast, the unadjusted template support score measures directly how well a query matches an authentic biochemical precedent across eight bond-change, functional-group, and stoichiometric views. We therefore evaluated this support score on the 5,000 held-out enzymatic queries of Integrated-5000 alongside 50,014 non-overlapping organic reactions from USPTO-50K^30,31^, using only held-out enzymatic queries to prevent self-retrieval from the 92,319-reaction training library. The resulting score distributions showed sharp bimodal separation with minimal overlap (Fig. 5a). Enzymatic reactions concentrated at high support scores around a median of 0.789, whereas organic reactions clustered around a median of 0.214 because reagent-driven steps such as transition-metal cross-couplings, harsh protecting-group cleavages, and electrophilic halogenations share little bond-change or stoichiometric similarity with curated enzymatic templates.

**Fig. 5.**
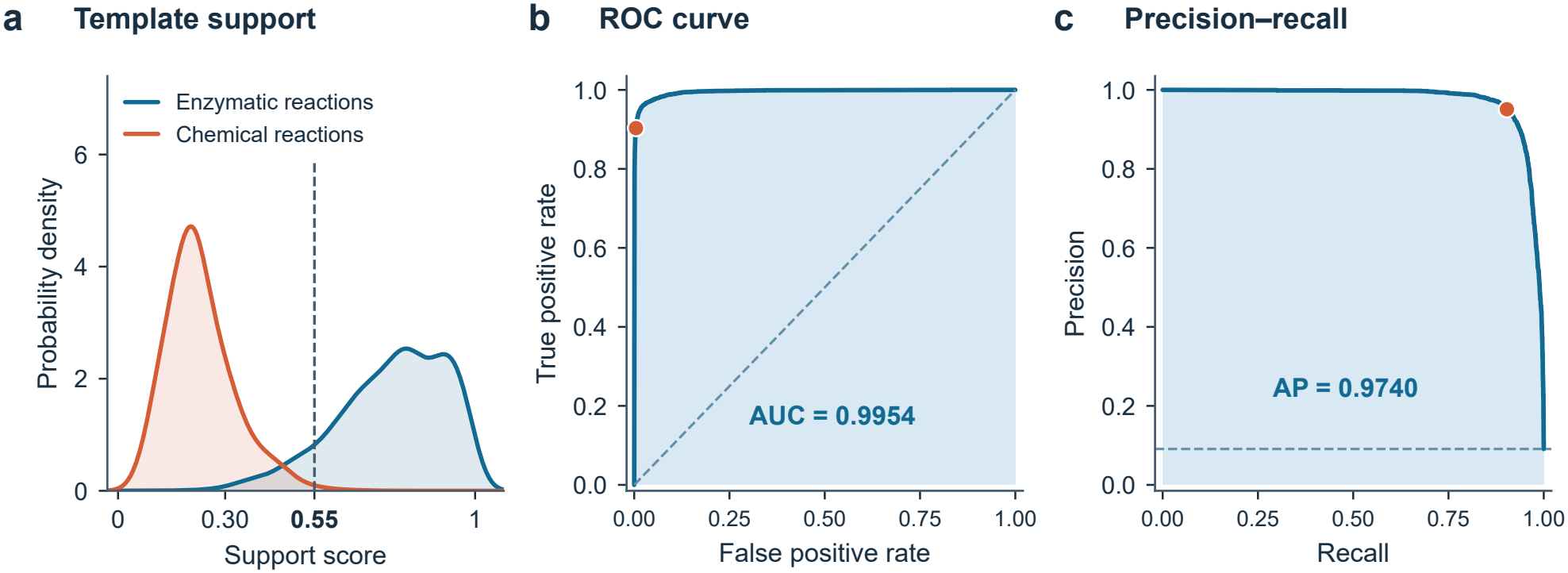
Discrimination between enzymatic and organic reactions using template support scores. **a**, Probability density distributions of top-class template support scores across *n* = 5, 000 held-out enzymatic test queries from Integrated-5000 and *n* = 50, 014 non-overlapping organic reactions from USPTO-50K (Chemical reactions). The vertical dashed line marks the *F*_1_-optimal cutoff at 0.55, and the 0.30 feasibility reference value is labeled on the horizontal axis. **b**, Receiver operating characteristic (ROC) curve across all distinct support scores (area under the curve = 0.9954). **c**, Precision–recall curve relative to the 9.09% enzymatic base rate (average precision = 0.9740). Orange circles in **b** and **c** indicate the 0.55 operating threshold (98.70% accuracy, 95.09% precision, 90.32% recall, and *F*_1_ = 0.9265).

Receiver operating characteristic and precision–recall analyses confirmed reliable discrimination across the entire threshold range, reaching an area under the ROC curve of 0.9954 and an average precision of 0.9740 (Fig. 5b,c). Grid scanning across [0, 1] identified 0.55 as the *F*_1_-optimal threshold, at which ReCITE-EC achieved 98.70% overall accuracy and *F*_1_ = 0.9265 with 95.09% precision and 90.32% recall; out-of-fold performance remained consistent under repeated grouped cross-validation (Supplementary Table 5). Beyond binary classification, the continuous support score bounded by the 0.30 and 0.55 reference marks in Fig. 5a provides a practical indicator of biocatalytic feasibility. Transformations scoring at or above 0.55 align closely with established enzyme mechanisms and can move directly to sequence mining. Conversely, reactions scoring below 0.30 lack recognizable biochemical precedents and are better carried out with chemical reagents; this low-score regime covers 80.36% of the organic reactions in USPTO-50K but only 0.34% of the held-out enzymatic queries. Intermediate scores between 0.30 and 0.55 capture transformations that share partial reaction-center motifs or functional-group conversions with known enzymes, encompassing heavily modified substrates and borderline chemical steps amenable to promiscuous enzyme screening or directed evolution.

To see how the eight chemical views organize reaction space without label supervision, we projected the normalized descriptor vectors into two dimensions through 64-component truncated singular value decomposition and *t*-distributed stochastic neighbor embedding (t-SNE; Fig. 6). We included all 97,319 singly annotated enzymatic reactions in this analysis because unsupervised embedding relies on neither template lookup nor fitted class labels. The projection separated the enzymatic collection into distinct regions corresponding to the seven primary enzyme classes EC 1 through EC 7 (Fig. 6a); even in the 64-dimensional cosine space prior to t-SNE, 92.79% of each reaction’s 15 nearest neighbors belonged to the same primary EC class against a random baseline of 30.21%. Joint embedding of all 97,319 enzymatic reactions and 50,000 organic reactions^32,33^ likewise partitioned biological and synthetic organic transformations into well-defined domains, and 15-nearest-neighbor domain purity in 64-dimensional cosine space reached 99.40% against 55.16% expected by chance (Fig. 6b).

**Fig. 6.**
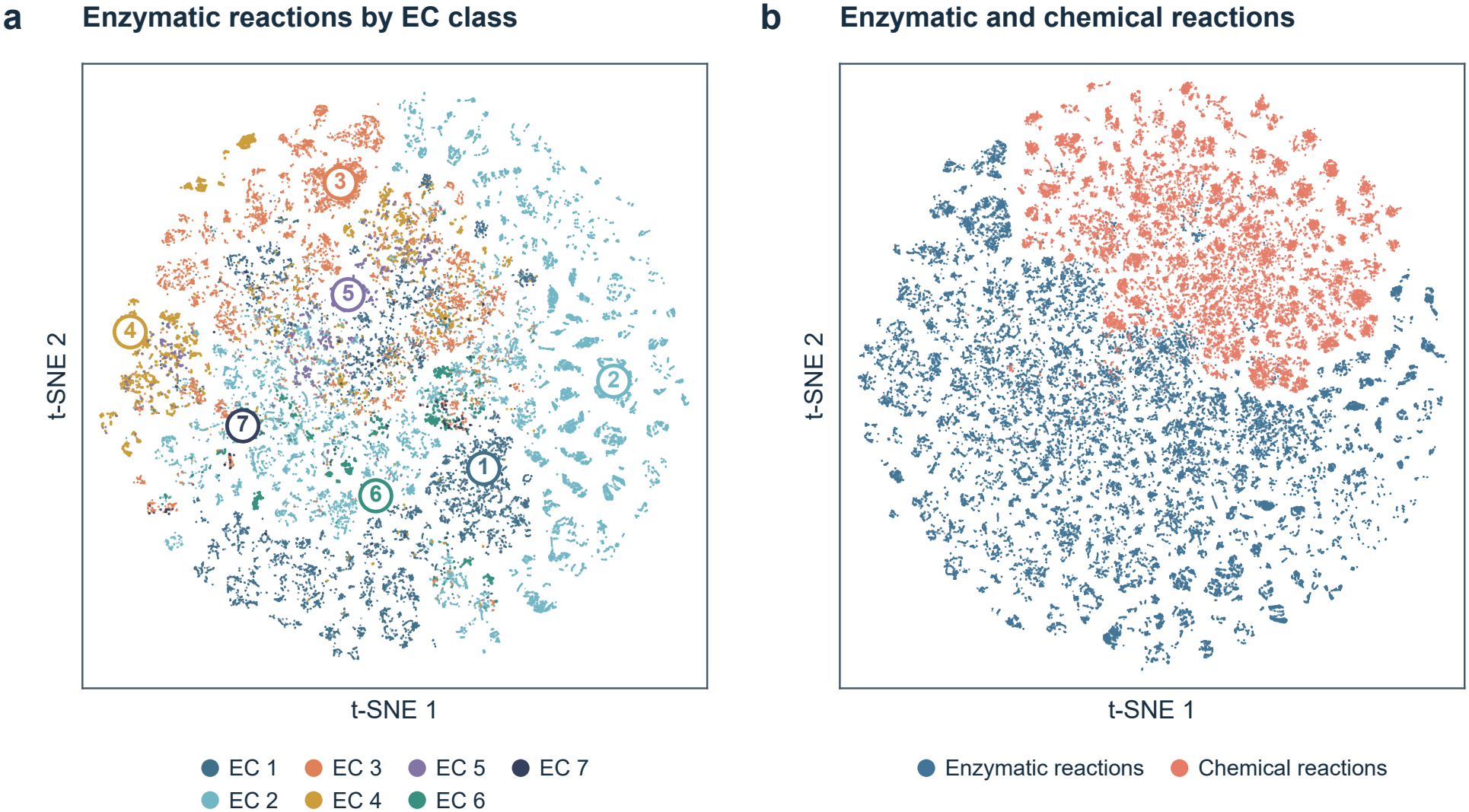
Unsupervised organization of enzymatic and organic reaction chemical space. **a**, Two-dimensional t-SNE projection of unit-normalized eight-view descriptor vectors after 64-dimensional truncated SVD without label supervision across all *n* = 97, 319 singly annotated enzymatic reactions, colored by primary enzyme class EC 1 through EC 7. Open circles numbered 1 to 7 mark local class-density peaks. **b**, Independent unsupervised SVD–t-SNE projection of the combined set of *n* = 97, 319 enzymatic reactions and *n* = 50, 000 organic reactions `(Chemical reactions)`.

Taken together, these unsupervised maps show that the eight explicit chemical views capture both the mechanistic boundaries among the seven primary enzyme classes and the structural divergence between enzymatic catalysis and conventional organic synthesis.

### Retrosynthetic planning of multi-step biocatalytic cascades

Automated retrosynthesis planners typically specify only the principal organic reactants and target products at each proposed disconnection and omit full cofactor stoichiometry (Fig. 1b). We tested ReCITE-EC under this simplified input format across two experimental enzymatic cascades that differ markedly in substrate novelty (Fig. 7). The first cascade constructs islatravir **6** (4’-ethynyl-2-fluoro-2’-deoxyadenosine), a nucleoside reverse transcriptase translocation inhibitor developed for human immunodeficiency virus type 1 (HIV-1) treatment and long-acting prophylaxis. Its non-natural 4’-ethynyl deoxyribose group and 2-fluoroadenine base confer high antiviral potency, yet early chemical syntheses required 12 to 18 steps before Huffman et al. developed an engineered cell-free enzymatic cascade^6^. The second cascade converts pyruvic acid **7** into (*R*)-acetoin **9** in one pot through (*S*)-2-acetolactic acid **8**^34^; acetoin is an optically active *α*-hydroxy ketone used as a food flavoring agent and a chiral four-carbon synthetic building block^35^.

**Fig. 7.**
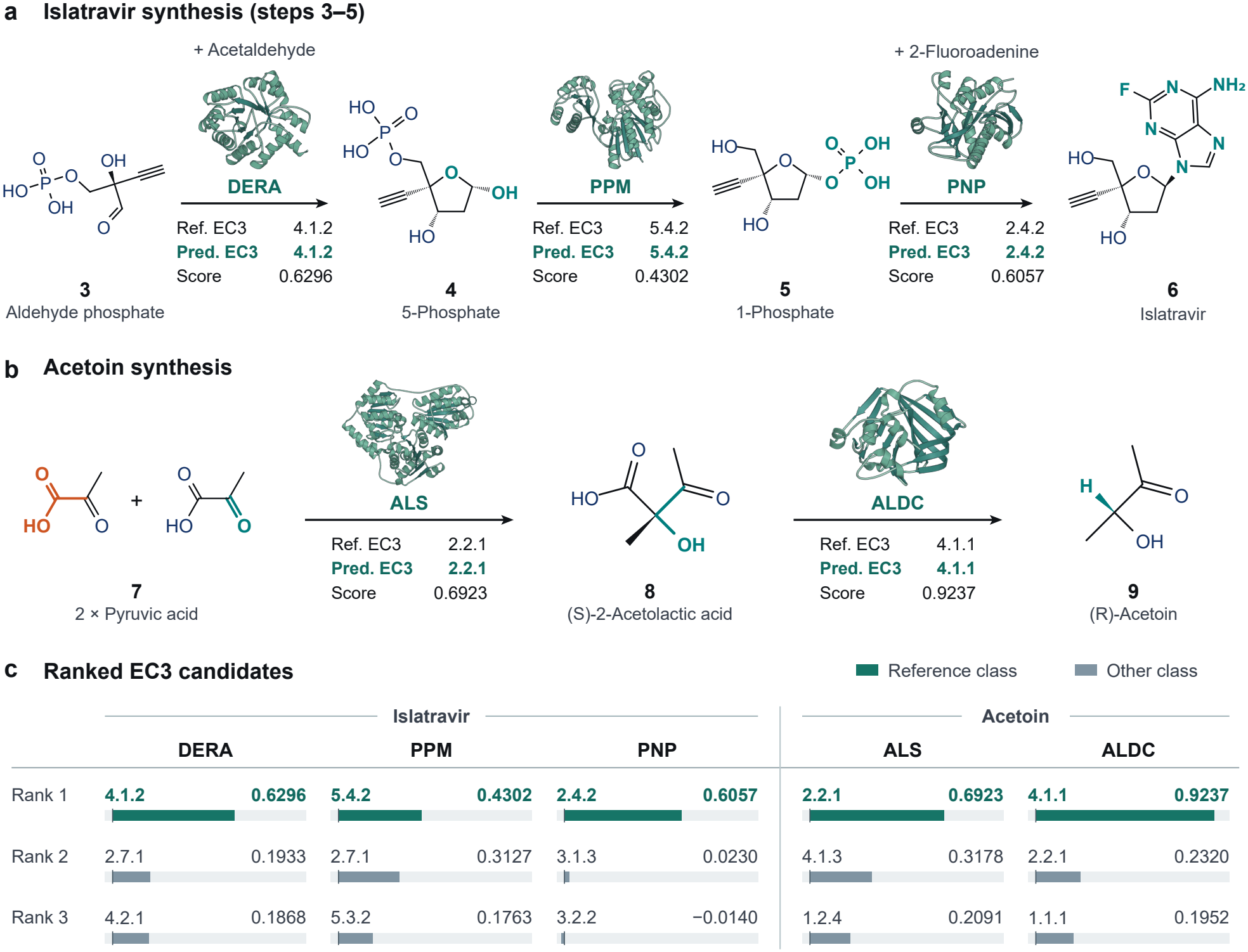
Multi-step biocatalytic retrosynthesis evaluation on the terminal islatravir and (*R*)-acetoin cascades. **a**, Steps 3–5 of the experimental cascade assembling islatravir **6** from aldehyde phosphate **3**: deoxyribose-phosphate aldolase (DERA) condenses **3** with acetaldehyde to form 5-phosphate **4**, phosphopentomutase (PPM) isomerizes **4** to 1-phosphate **5**, and purine nucleoside phosphorylase (PNP) couples **5** with 2-fluoroadenine to yield **6. b**, Two-enzyme cascade converting pyruvic acid **7** into (*R*)-acetoin **9** through (*S*)-2-acetolactic acid **8** via acetolactate synthase (ALS) and acetolactate decarboxylase (ALDC). In **a** and **b**, only principal organic reactants and products were supplied to the frozen ReCITE-EC model trained on Integrated-5000; labels beneath reaction arrows list the reference EC3 class, top predicted EC3 class, and ranking score, colored atoms and bonds highlight key bond changes, and protein ribbons depict representative enzyme structures. **c**, Top three predicted EC3 candidates and ranking scores across the five steps in **a** and **b** plotted on a shared score axis, where short vertical ticks mark zero, teal bars indicate the ground-truth EC3 class, and gray bars denote competing candidates.

We first evaluated steps 3 through 5 of the islatravir route, which assemble the nucleoside core through aldol condensation and furanose cyclization, intramolecular phosphate transfer, and glycosidic C–N coupling (Fig. 7a). In this three-step sequence, deoxyribose-phosphate aldolase (DERA) condenses aldehyde phosphate **3** with acetaldehyde to form 5-phosphate **4**, phosphopentomutase (PPM) isomerizes **4** to 1-phosphate **5**, and purine nucleoside phosphorylase (PNP) couples **5** with 2-fluoroadenine to yield islatravir **6**. Bidirectional structural searches across all 92,319 training templates of Integrated-5000 found no matching principal substrate–product pairs even without stereochemistry, and none of the ethynyl-substituted products **4** through **6** appeared anywhere in the training set. The frozen ReCITE-EC model trained on the Integrated-5000 training split ranked the true EC3 sub-subclass first across all three transformations from principal organic reactants and products alone: it assigned EC 4.1.2 to DERA with a ranking score of 0.6296, EC 5.4.2 to PPM with 0.4302, and EC 2.4.2 to PNP with 0.6057 (Fig. 7a,c). Furthermore, the top supporting fourth-level entries returned for these steps were EC 4.1.2.4, EC 5.4.2.7, and EC 2.4.2.1, which match the wild-type parent enzyme entries chosen for directed evolution in the original cascade^6^. By comparison, single-view masked DRFP nearest-neighbor search recovered only the final PNP step and misclassified DERA as EC 4.2.1 and PPM as EC 3.1.3 because the 4’-ethynyl group reduced whole-molecule fingerprint similarity. In the full five-step route, two upstream alcohol-oxidation and phosphorylation steps convert 2-ethynylglycerol into intermediate **3**; ReCITE-EC ranked both ground-truth classes EC 1.1.3 and EC 2.7.1 second even when queried without O_2_ or ATP/ADP cofactors and thereby achieved 5/5 top-2 recall across the complete route.

ReCITE-EC also ranked the true sub-subclass first for both steps of the (*R*)-acetoin cascade from principal organic structures alone (Fig. 7b,c). It assigned EC 2.2.1 and supporting entry EC 2.2.1.6 to acetolactate synthase (ALS) at a ranking score of 0.6923, and it assigned EC 4.1.1 and supporting entry EC 4.1.1.5 to acetolactate decarboxylase (ALDC) at 0.9237; in both steps, the top score clearly separated the true class from the second-ranked candidates at 0.3178 and 0.2320. Taken together, these two routes show that ReCITE-EC handles simplified retrosynthetic inputs reliably across both canonical metabolic reactions and heavily modified pharmaceutical intermediates where single-fingerprint search breaks down.

### Retrosynthetic planning of a hybrid chemoenzymatic route

Hybrid chemoenzymatic synthesis combines chemical reagents with enzymatic transformations and has become an important alternative to purely chemical or purely biological routes. Planning such hybrid pathways from principal reactant and product structures alone is computationally demanding: at each disconnection, a model must first decide whether chemical or enzymatic catalysis is appropriate and then identify a traceable enzyme family for each biological step. We evaluated ReCITE-EC in this regime on a two-step chemoenzymatic synthesis of (*R*)-2-(3,5-dimethoxyphenyl)propanoic acid **(*R*)-5a** reported by Pfizer process chemists^36^ (Fig. 8). Chiral *α*-arylpropanoic acids are core pharmacophores in non-steroidal anti-inflammatory profens and several clinical drug candidates, but traditional asymmetric routes usually require precious-metal chiral catalysts or classical diastereomeric resolutions. Blakemore et al. developed a telescoped sequence combining palladium-catalyzed hydrogenolysis of dibenzyl ester **3a** with cofactor-free asymmetric decarboxylation of prochiral arylmalonic acid **4a** by arylmalonate decarboxylase (AMDase), obtaining **(*R*)-5a** from **3a** in 79% yield and 99% enantiomeric excess while also isolating the stable intermediate **4a** in 94% yield in a separate experiment^36^. We queried the frozen ReCITE-EC model trained on the Integrated-5000 training split using only the principal reactant and product of each step. Exhaustive searches across all 92,319 training templates and 5,000 test queries confirmed that **3a, 4a**, and **(*R*)-5a** never appeared on either side of any reaction in the dataset.

**Fig. 8.**
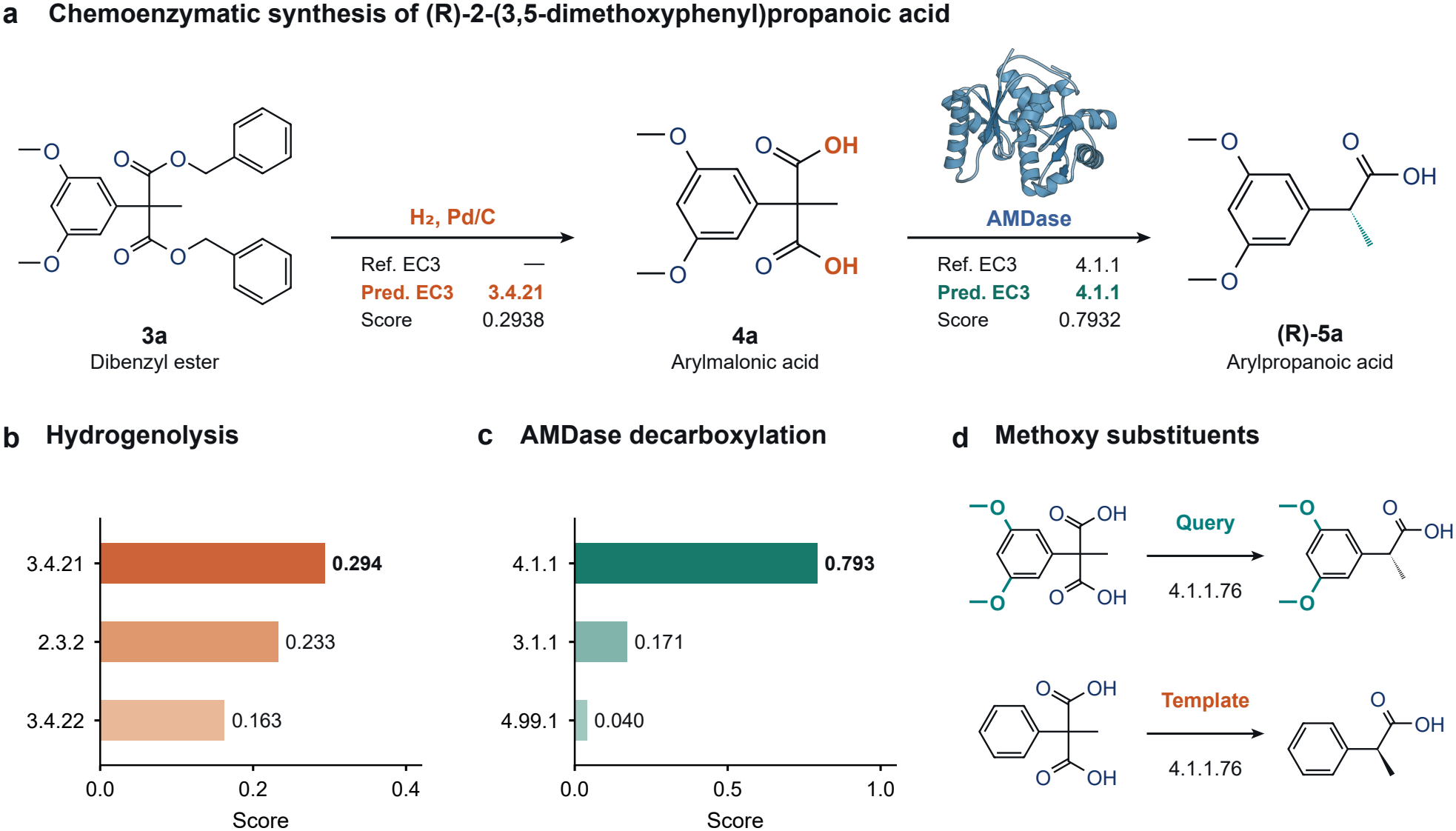
Hybrid chemoenzymatic retrosynthesis evaluation and template traceability for (*R*)-2-(3,5-dimethoxyphenyl)propanoic acid. **a**, Two-step chemoenzymatic route in which dibenzyl ester **3a** undergoes palladium-catalyzed hydrogenolysis (H_2_, Pd/C) to form prochiral arylmalonic acid **4a** and arylmalonate decarboxylase (AMDase; representative ribbon structure PDB 3DTV, chain D^38^) catalyzes asymmetric decarboxylation of **4a** to (*R*)-2-(3,5-dimethoxyphenyl)propanoic acid **(*R*)-5a**. Only principal reactant and product structures were supplied to the frozen ReCITE-EC model trained on Integrated-5000; the horizontal bar under Ref. EC3 indicates that the chemical step carries no reference EC assignment. **b,c**, Top three predicted EC3 candidates and ranking scores for chemical hydrogenolysis (**b**) and enzymatic AMDase decarboxylation (**c**) on step-specific score axes. **d**, Side-by-side structural comparison between the query AMDase decarboxylation (**4a *→* (*R*)-5a**) and its top retrieved EC 4.1.1.76 reference template from ECREACT, in which unsubstituted 2-methyl-2-phenylmalonic acid undergoes decarboxylation to (*S*)-2-phenylpropanoic acid. The comparison shows the conserved decarboxylation center, the two *meta*-methoxy substituents unique to **4a** (teal), and the opposite product configuration revealed by template inspection.

Evaluation of the two consecutive steps shows how ReCITE-EC separates chemical steps from enzymatic transformations along a candidate route (Fig. 8a–c). The model returned low ranking scores for the reductive debenzylation of **3a** to **4a**: serine endopeptidase EC 3.4.21 ranked first at 0.2938 through partial benzyl-ester cleavage similarity, while EC 2.3.2 and EC 3.4.22 followed at 0.2326 and 0.1627 (Fig. 8b). Its unadjusted template support score was only 0.2130, which sits below both the 0.55 enzymatic threshold and the 0.30 feasibility reference mark from Fig. 5a. This low support score indicates that double hydrogenolysis lacks a close biochemical precedent in the reference library and is better assigned to chemical catalysis. By contrast, ReCITE-EC assigned carboxy-lyase class EC 4.1.1 a top ranking score of 0.7932 for the asymmetric decarboxylation of **4a** to **(*R*)-5a**; this score substantially exceeded those of EC 3.1.1 at 0.1710 and EC 4.99.1 at 0.0400, and the step’s template support score of 0.6071 surpassed the 0.55 cutoff (Fig. 8c).

Closer inspection of the retrieved reference template for the decarboxylation step shows how traceable reaction evidence informs downstream enzyme selection and engineering (Fig. 8d). ReCITE-EC linked its EC 4.1.1 prediction to fourth-level entry EC 4.1.1.76 for arylmalonate decarboxylase through an ECREACT record that converts unsubstituted 2-methyl-2-phenylmalonic acid to (*S*)-2-phenylpropanoic acid. Comparing the query reaction directly with this retrieved template reveals three specific chemical details that black-box class scores cannot provide. First, the prochiral *α*-methyl-*α*-arylmalonate decarboxylation center is identical in both reactions and confirms EC 4.1.1.76 as the target enzyme family. Second, structural differences between the substrates are limited to two *meta*-methoxy groups on the aromatic ring of **4a**. Third, the eight template similarity views operate on planar bond topology, and public EC 4.1.1.76 records include both wild-type (*R*)-selective and engineered (*S*)-selective AMDase variants^37,38^; displaying the (*S*)-configured template product therefore prompts chemists to select the wild-type (*R*)-selective AMDase lineage during UniProt sequence retrieval and evaluate binding-pocket tolerance toward the *meta*-methoxy groups.

## Discussion

Identifying enzymes capable of catalyzing a target chemical transformation is the key to the biosynthesis of chemicals. Here, we present ReCITE-EC, an interpretable reaction-to-function framework that achieves leading predictive accuracy across diverse benchmarks while pairing every predicted enzyme class with transparent multi-view similarity scores and a verifiable reference reaction. By uniting high accuracy on unfamiliar synthetic scaffolds with end-to-end interpretability, ReCITE-EC resolves the longstanding trade-off between cross-scaffold generalization and chemical traceability. Three synergistic design principles underpin these capabilities. First, integrating seven complementary metabolic and biocatalytic reaction repositories while preserving provenance tags establishes broad coverage across both primary metabolism and preparative biocatalysis. Second, coupling dual-channel candidate retrieval across local reaction centers and global differential fingerprints with eight explicit chemical similarity views maintains sensitivity to core bond rearrangements even when pharmaceutical intermediates carry bulky non-natural substituents that depress single-fingerprint similarity. Third, encoding unmapped reactions as direction-invariant chiral Morgan substructure counts and restricting bounded linear SVM adjustments strictly to template-supported EC3 classes incorporates dataset-wide statistical regularities while anchoring every prediction to an authentic biochemical precedent.

Explicit interpretability and an inspectable reference reaction alongside every prediction fundamentally reshape how experimentalists act on computational EC recommendations. In enzyme discovery and process development, a predicted EC number acts as a concrete mechanistic hypothesis that guides gene synthesis, heterologous expression, activity assays, and directed evolution. End-to-end sequence, graph, and multimodal classifiers compress input transformations into opaque class scores and obscure whether a confident prediction reflects an exact reaction-center match, a superficial scaffold correlation, or incomplete stoichiometry. By exposing decomposed similarity scores and returning the highest-scoring reference reaction with its finest native EC entry for each predicted EC3 class, ReCITE-EC enables chemists to audit the mechanistic validity of a recommendation prior to wet-lab experimentation. Researchers can directly verify that the cleaved and formed bonds match the target transformation and inspect how non-natural motifs, such as ethynyl or methoxy substituents, are positioned relative to the catalytic center to judge whether wild-type homolog screening is likely to succeed or targeted active-site engineering will be required.

Beyond classifying established biochemical reactions, ReCITE-EC’s template support score provides a quantitative criterion for evaluating biocatalytic feasibility and prospecting for new enzymatic transformations across synthetic organic chemistry. As demonstrated by the sharp separation between enzymatic and organic reaction distributions, high support scores denote transformations immediately suited for sequence mining, whereas very low scores identify reagent-driven steps, such as protecting-group cleavages or transition-metal cross-couplings, that remain better served by chemical synthesis. Equally informative for biocatalyst discovery is the intermediate transition regime between 0.30 and 0.55. Organic transformations falling within this window lack close whole-molecule counterparts in current biochemical repositories, yet share partial reaction-center topology and functional-group conversions with documented enzymes. Systematic screening of industrial manufacturing routes or large organic reaction repositories for steps within this transition regime offers a principled strategy to prioritize chemical transformations amenable to replacement via promiscuous wild-type enzymes or directed evolution.

Although ReCITE-EC demonstrates strong performance and interpretability across benchmarks and synthesis routes, several limitations define concrete directions for future improvement. First, prediction accuracy remains higher at the third-level mechanistic sub-subclass (EC3) than at the fourth-level substrate-specific entry (EC4). Because the linear SVMs operate at the EC3 level, sibling EC4 entries within a given sub-subclass share an identical class-level score adjustment, so their relative ordering depends solely on unweighted eight-view template similarity even though the ground-truth EC4 entry resides within the top ten unmerged candidate entries for over 60% of top-1 EC4 misses. A second-stage ranker within each EC3 class that incorporates three-dimensional active-site pocket geometry and substrate conformer descriptors, trained on datasets annotated for regio- and stereoselectivity, could sharpen substrate-level resolution. Second, omitting cofactors and inorganic species in simplified retrosynthetic queries can introduce directional symmetry for redox transformations or reversible group transfers; coupling ReCITE-EC with automated stoichiometry balancing or directional substructure-count features would mitigate this ambiguity. Third, because ReCITE-EC requires explicit template support by design, it generalizes across novel substrate combinations and unseen EC4 reactions within documented sub-subclasses, yet cannot extrapolate to entirely uncharacterized EC3 mechanisms and remains constrained by data scarcity in ultra-rare enzyme families.

In summary, ReCITE-EC provides an accurate and interpretable reaction-evaluation engine linking upstream computer-aided synthesis planning with downstream protein discovery and engineering. From principal reactant and product structures alone, ReCITE-EC can evaluate multi-step pathways generated by automated retrosynthesis planners^9,10^ to partition candidate routes into chemical and biocatalytic steps and attach traceable EC3 and EC4 hypotheses to each biological disconnection. Downstream, these narrowed enzyme families and concrete reference reactions interface directly with sequence- and structure-based function predictors^8,11,12^ as well as generative protein design workflows to retrieve and engineer catalytic sequences from genomic databases. As high-throughput functional assays continue to expand curated enzymatic reaction space, integrating statistical substructure learning with verifiable reaction templates offers a transparent, scalable foundation for enzyme discovery, hybrid chemoenzymatic route design, and sustainable biomanufacturing.

## Methods

### Reaction collections and benchmark partitions

All chemical reactions were represented as reactant-to-product strings in the simplified molecular-input line-entry system (SMILES)^39^. To construct the integrated enzymatic reaction dataset, we aggregated annotated records from seven public repositories: ECREACT^10^, CARE^7^, EnzymeMap^25^, MetaNetX^26^, Rhea^27^, BRENDA^28^, and Reactome^29^. Reaction strings were parsed, stripped of atom-mapping indices, canonicalized at the molecule level, and filtered to retain entries carrying complete four-part EC annotations. Deduplicating identical canonical reaction–EC4 pairs while preserving all contributing source tags yielded 130,369 distinct reaction–EC4 records across 108,906 unique reaction strings. Upper-level hierarchical annotations from EC1 through EC3 were derived by truncating four-field codes at the corresponding period delimiter while retaining trailing zeros and official placeholder tokens.

We evaluated three separately fitted benchmark partitions by reconstructing the template index and refitting the linear SVMs strictly within each benchmark’s training split (Supplementary Table 1). For Integrated-5000, we selected the 97,319 canonical reactions carrying a single complete EC4 annotation from the integrated collection and held out a stratified test set of 5,000 queries by sampling one to five reactions per selected EC4 entry, leaving 92,319 training and template reactions spanning 282 EC3 classes. For ECREACT-5419, we adopted the BEC-Pred benchmark partition^20^ after removing 233 of the original 5,652 test strings that appeared verbatim in the training split; 34 test queries containing incomplete EC placeholders were retained in the evaluation denominator, and the 45,209 training rows yielded 45,205 valid templates spanning 300 EC3 classes. For CARE, we used the official task 2 easy split^7^, comprising 61,373 training records across 245 EC3 classes and 393 test queries. Primary comparisons retained each benchmark’s exact partition; as a post hoc sensitivity check, we also evaluated accuracy after excluding 68, 20, and 84 test queries on Integrated-5000, ECREACT-5419, and CARE, respectively, whose canonical reactants and products matched a training record in either reaction direction (Supplementary Table 1).

### Template representations, similarity functions, and dual-channel retrieval

In the template branch, molecular graphs were standardized using RDKit v2026.09.1 while preserving input component order. Common inorganic species, including water, protons, molecular oxygen, ammonia, carbon dioxide, inorganic phosphate, and pyrophosphate, together with common biochemical cofactors were detected using 45 curated SMARTS patterns applied in a two-stage protocol pairing rapid screening patterns with structurally anchored verification patterns. Whole-molecule masking prior to substrate and DRFP encoding was restricted to verified inorganic species and nicotinamide cofactors, specifically NAD^+^, NADH, NADP^+^, and NADPH. Organic cosubstrates and coenzyme-A-linked intermediates were retained to preserve carbon-skeleton transformations, and a fallback rule retained the heaviest organic molecule whenever masking would otherwise empty one side of a reaction. Local reaction centers were extracted from covalent bond changes between reactant and product graphs together with the one-bond atomic neighborhoods of modified atoms, applying atom-level cofactor masking on the reactant side.

Each query reaction *q* and reference template *t* was encoded into eight explicit chemical views: (1) a 2,048-bit differential reaction fingerprint with maximum radius 3 (DRFP)^17^; (2) a 2,048-bit radius-2 Morgan fingerprint^40^ of the masked local reaction center; (3) a 2,048-bit radius-2 Morgan fingerprint of the masked substrates; (4) a 170-bit binary vector indicating gain or loss across 85 RDKit functional-group fragments; (5) a 2,048-bit binary vector encoding absolute differences in atom-pair fingerprints^41^; (6) a 20-dimensional vector counting formed and broken bonds across ten element-pair categories, namely C–C, C–O, C–N, C–S, C–P, O–P, C–F, C–Cl, C–Br, and other; (7) a 7-dimensional vector of product-minus-reactant physicochemical property shifts covering logP, topological polar surface area, molecular weight scaled by 10^*−*2^, hydrogen-bond acceptors, hydrogen-bond donors, rotatable bonds, and fraction of *sp*^3^ carbons; and (8) an 8-dimensional vector of net elemental count changes across C, N, O, P, S, F, Cl, and Br.

Denoting the feature vectors of query *q* and template *t* in view *h* ∈ *{*1, …, 8*}* by *u*_*h*_ and *v*_*h*_, binary views (*h* = 1, …, 5) were compared via Tanimoto similarity, defined as zero when both vectors vanish, whereas continuous difference views (*h* = 6, 7, 8) were compared via normalized *L*_1_ similarity:

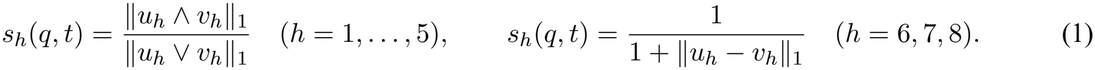

On Integrated-5000 and CARE, candidate templates were retrieved as the ordered union of the 3,000 nearest neighbors in reaction-center cosine similarity and unique additions from the 1,000 nearest neighbors in masked DRFP Tanimoto similarity. On ECREACT-5419, all 45,205 valid templates were scored exhaustively, discarding entries whose unweighted eight-view mean similarity was non-positive prior to rule adjustment. For each recalled native EC label *e* and its EC3 prefix *c* = *p*(*e*), the entry-level template score *A*_*e*_(*q*) and class-level template support *T*_*c*_(*q*) were defined as

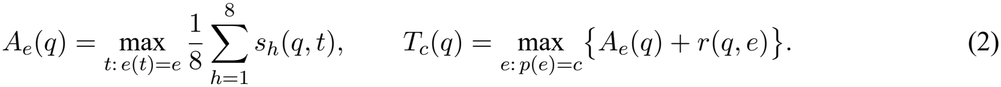

Here *r*(*q, e*) = 0.05 is a conservative isomerase conservation term applied only when *e* belongs to primary class EC 5, the sum of absolute elemental count changes in *q* is below 1, and the sum of absolute shifts in logP and topological polar surface area is below 0.5; otherwise *r*(*q, e*) = 0. The first native entry attaining *T*_*c*_(*q*) defines the supporting EC4 entry and traceable reference reaction for class *c* (Supplementary Algorithm 1).

### Direction-invariant substructure encoding and bounded linear SVM reranking

In the supervised branch, reaction strings were parsed with RDKit v2025.03.6, removing atom-mapping indices while preserving stereochemical annotations. Canonical molecule SMILES strings were sorted alphabetically within each reaction side and then lexicographically across the two sides to construct a direction-independent reaction key. Deduplicating training records by unique reaction-key and EC3 pairs retained the first valid entry, yielding 91,832, 45,123, and 41,791 classifier training samples on Integrated-5000, ECREACT-5419, and CARE, respectively. Each molecule was converted into a 4,096-bin radius-2 chiral Morgan count vector and summed across components on each side to obtain side count vectors *a*,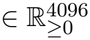. Denoting Euclidean normalization to unit *L*_2_ norm by *N* (*·*), which leaves zero vectors unchanged, the 8,192-dimensional direction-invariant feature vector *x* was constructed by concatenating a normalized log-difference block with a weighted log-sum context block:

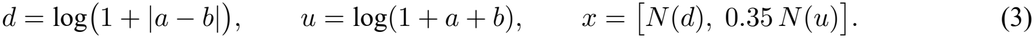

For each EC3 class *c* represented in the classifier training table, we fitted a one-versus-rest *L*_2_-regularized linear SVM with squared hinge loss using `LinearSVC` in scikit-learn 1.6.1^42^, setting target labels *y*_*ic*_ = +1 if sample *i* belonged to class *c* and *−*1 otherwise, with penalty *C* = 10, dual optimization, intercept scaling 1, stopping tolerance 0.005, a maximum of 3,000 iterations, and random seed 4721:

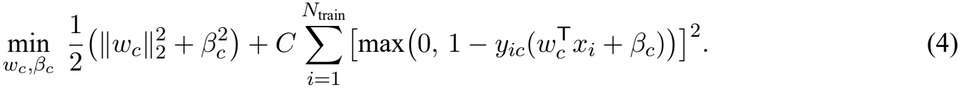

During inference on query *q*, each template-supported EC3 class *c* was evaluated by its linear decision margin 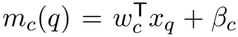, assigning *m*_*c*_ = *−*2 to classes absent from classifier training and *δ*_*c*_ = 0 if supervised encoding failed, to obtain the bounded reranking adjustment *δ*_*c*_(*q*) ∈ [*−*0.30, +0.30] and final ranking score *R*_*c*_(*q*):

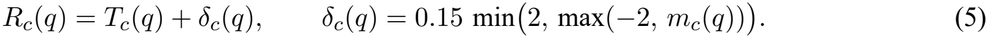

Template-supported EC3 classes were ranked in stable descending order of *R*_*c*_(*q*) to return up to ten distinct predictions, returning an empty list if template encoding failed. Because ranking scores represent uncalibrated decision values, they may lie outside [0, 1]. Architectural hyperparameters, specifically *k*_RC_ = 3, 000, *k*_DRFP_ = 1, 000, context weight 0.35, SVM penalty *C* = 10, clip bound 2, and scale factor 0.15, were selected during method development via grouped threefold cross-validation across four training sets comparing 284 retrieval-scoring configurations and 20 classifier families, in which the count-based linear SVM achieved 92.789% mean out-of-fold EC3 accuracy compared with 92.578% for a multilayer perceptron, and were held frozen across all benchmarks, ablations, and synthesis case studies.

### Baseline comparators, evaluation metrics, and statistical analysis

Exhaustive masked DRFP^17^ nearest-neighbor search computed Tanimoto similarities across each benchmark’s complete template pool under identical cofactor-masking rules. For reaction-only comparison, CREEP^7^ and CLIPZyme^22^ employed the authors’ pre-trained reaction encoders to rank training-class centroids by cosine similarity; CLIPZyme used the provided atom mappings on CARE^7^ and computed atom mappings on Integrated-5000 and ECREACT-5419, successfully encoding 4,936, 5,410, and 391 queries on the three benchmarks, respectively, with failed encodings counted as incorrect in the full evaluation denominator. BEC-Pred^20^ used its released pre-trained transformer weights and `SmilesTokenizer` truncated at 512 tokens, predicting up to the EC3 level. DeepSeek-V4.1-Flash evaluations used archived zero-shot prompt responses generated with thinking mode enabled at high reasoning effort on Integrated-5000.

Across *M* test queries with ground-truth labels *y*_*i*_ and top-*k* predicted sets *Ŷ*_*k*_ (*q*_*i*_) at a target EC level, setting *Ŷ*_*k*_ (*q*_*i*_) = ∅ for empty or failed outputs, query-level top-*k* accuracy and class-balanced macro-recall over the set of represented test classes *C*_test_, with 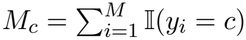 queries in class *c*, were computed as

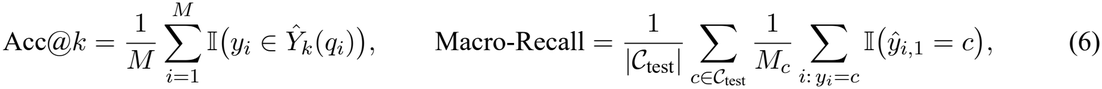

where I(*·*) denotes the indicator function and *ŷ*_*i*,1_ is the top-1 prediction. Paired top-1 differences between ReCITE-EC and each baseline were evaluated from discordant query counts, with *n*_10_ queries predicted correctly only by ReCITE-EC and *n*_01_ predicted correctly only by the baseline, via the two-sided exact conditional McNemar test without multiplicity adjustment^43,44^:

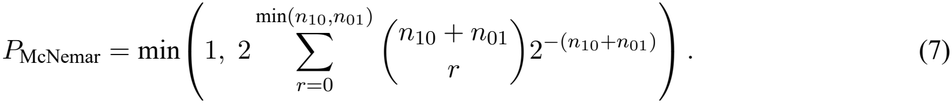

Tenfold cross-validation ablations partitioned all 97,319 singly annotated reactions into ten fixed folds, rebuilding template indices and refitting linear SVMs strictly inside each training fold while reporting total hit counts alongside fold means and sample standard deviations (Fig. 4 and Supplementary Table 3). Structured out-of-distribution holdouts, covering random reaction, complete EC4 entry, complete EC3 class, molecule-set, and Rhea repository holdouts, together with 1,000-query input-perturbation tests covering SMILES randomization, component reordering, and reaction-direction reversal, were conducted across the singly annotated reaction pool (Supplementary Table 4).

### Enzymatic-versus-organic discrimination, chemical space projection, and route case studies

To evaluate discrimination between enzymatic and organic reactions, we combined the 5,000 held-out enzymatic queries of Integrated-5000 as the positive class with the 50,016-reaction USPTO-50K retrosynthesis dataset as the negative class^30,31^; excluding 2 reactions whose canonicalized reactants and products matched Integrated-5000 training records yielded 50,014 organic queries and *N* = 55, 014 total reactions. Each query was scored by the unadjusted template support *T*_*c*_(*q*) of its top-ranked class selected by *R*_*c*_(*q*), assigning zero to empty outputs. Empirical ROC and precision–recall curves were evaluated across all distinct observed scores. At a threshold *τ*, precision, recall, *F*_1_ score, and overall accuracy were computed from true positives TP(*τ*), false positives FP(*τ*), true negatives TN(*τ*), and false negatives FN(*τ*) as

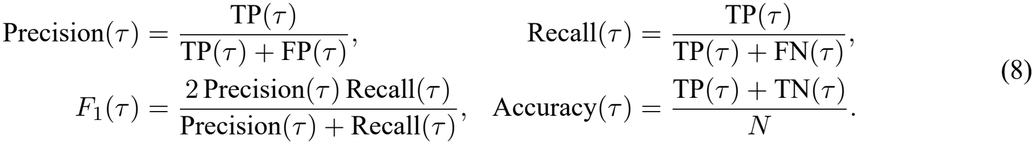

Grid scanning across *τ* ∈ [0, 1] in increments of 0.01 identified *τ* = 0.55, and threshold stability was verified via 20 repetitions of fivefold cross-validation grouped by canonical reaction string with model scores held fixed (Supplementary Table 5).

Unsupervised reaction maps were fitted independently on the 97,319 singly annotated enzymatic reactions and on the combined set of 147,319 reactions obtained by adding the 50,000-reaction USPTO-50K classification set distributed with RXNFP^32,33^. Each of the eight descriptor blocks was normalized to unit *L*_2_ norm, concatenated, and renormalized to unit length prior to applying 64-component randomized truncated SVD^45^ followed by two-dimensional t-SNE^46^ with perplexity 50, 1,000 iterations, and random seed 20261029 without label input. Local neighborhood structure in 64-dimensional cosine space was quantified prior to t-SNE via *K* = 15 nearest-neighbor label purity alongside the random class-frequency prior:

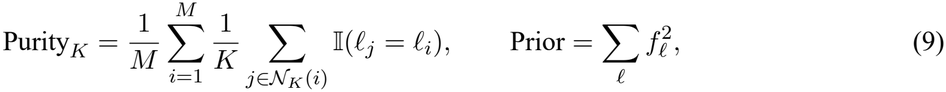

where *N*_*K*_(*i*) denotes the 15 nearest neighbors of reaction *i* excluding itself, *l*_*i*_ is its primary EC class or reaction-domain label, and *f*_*l*_ is the empirical frequency of label *l*. Numbered circles in Fig. 6a mark the data point closest to each primary EC class density peak evaluated on a 180 *×* 180 Gaussian-smoothed grid with a standard deviation of 4 bins.

All retrosynthetic route case studies used the frozen ReCITE-EC model trained on the Integrated-5000 training split without parameter tuning or route-specific template additions. To match standard retrosynthetic inputs, every step in the islatravir cascade^6^, the (*R*)-acetoin cascade^34^, and the (*R*)-2-(3,5-dimethoxyphenyl)propanoic acid chemoenzymatic route^36^ was queried using only its principal organic reactants, retaining organic cosubstrates that contribute carbon atoms to the product skeleton together with their stoichiometry, and target product, omitting cofactors, inorganic byproducts, chemical catalysts, and enzyme names; by contrast, the schematic example in Fig. 1a depicts the principal organic structures of a cyclohexanone monooxygenase oxidation scored with full cofactor stoichiometry. Principal substrate–product pairs and individual route intermediates were checked bidirectionally across all 92,319 training templates and 5,000 test queries after stripping atom maps, neutralizing ionizable charges, and comparing canonical SMILES with and without stereochemistry alongside standard InChIKey connectivity blocks^47^. Auxiliary cofactor-regeneration enzymes and chemical steps were excluded from enzymatic accuracy denominators.

## Data availability

The integrated enzymatic reaction dataset, benchmark partitions, pre-trained model weights, and evaluation outputs generated in this study have been deposited in Zenodo at https://doi.org/10.5281/zenodo.25183218.

## Code availability

The complete ReCITE-EC training and inference workflow is detailed in Methods and Supplementary Algorithm 1. Source code, training and inference pipelines, and figure reproduction scripts are publicly available on GitHub at https://github.com/yunyun3906/ReCITE-EC and archived in Zenodo at https://doi.org/10.5281/zenodo.25183218.

## Author contributions

Y.D. conceived, designed, and led the study. Y.D. and Y.S. developed the software, curated the reaction datasets, and performed the evaluations. Y.D. analyzed the results and wrote the manuscript. Y.H. contributed to manuscript revision. G.J., Z.L., and D.L. supervised the project. All authors reviewed and revised the manuscript.

## References

1. Bornscheuer, U. T. et al. Engineering the third wave of biocatalysis. Nature 485, 185–194 (2012).

2. Bell, E. L. et al. Biocatalysis. Nat. Rev. Methods Primers 1, 46 (2021).

3. Sheldon, R. A. & Woodley, J. M. Role of biocatalysis in sustainable chemistry. Chem. Rev. 118, 801–838 (2018).

4. Arnold, F. H. Directed evolution: bringing new chemistry to life. Angew. Chem. Int. Ed. 57, 4143–4148 (2018).

5. Savile, C. K. et al. Biocatalytic asymmetric synthesis of chiral amines from ketones applied to sitagliptin manufacture. Science 329, 305–309 (2010).

6. Huffman, M. A. et al. Design of an in vitro biocatalytic cascade for the manufacture of islatravir. Science 366, 1255–1259 (2019).

7. Yang, J. et al. CARE: a benchmark suite for the classification and retrieval of enzymes. In Advances in Neural Information Processing Systems 37, 3094–3121 (2024).

8. Liu, Y. et al. A geometric foundation model for enzyme retrieval with evolutionary insights. Nat. Catal. 9, 148–160 (2026).

9. Finnigan, W., Hepworth, L. J., Flitsch, S. L. & Turner, N. J. RetroBioCat as a computer-aided synthesis planning tool for biocatalytic reactions and cascades. Nat. Catal. 4, 98–104 (2021).

10. Probst, D. et al. Biocatalysed synthesis planning using data-driven learning. Nat. Commun. 13, 964 (2022).

11. Yu, T. et al. Enzyme function prediction using contrastive learning. Science 379, 1358–1363 (2023).

12. Song, Y. et al. Accurately predicting enzyme functions through geometric graph learning on ESMFold-predicted structures.Nat. Commun. 15, 8180 (2024).

13. McDonald, A. G. & Tipton, K. F. Enzyme nomenclature and classification: the state of the art. FEBS J. 290, 2214–2231 (2023).

14. Hu, Q.-N. et al. Assignment of EC numbers to enzymatic reactions with reaction difference fingerprints. PLoS ONE 7, e52901 (2012).

15. Rahman, S. A., Martinez Cuesta, S., Furnham, N., Holliday, G. L. & Thornton, J. M. EC-BLAST: a tool to automatically search and compare enzyme reactions. Nat. Methods 11, 171–174 (2014).

16. Hadadi, N., MohammadiPeyhani, H., Miskovic, L., Seijo, M. & Hatzimanikatis, V. Enzyme annotation for orphan and novel reactions using knowledge of substrate reactive sites. Proc. Natl Acad. Sci. USA 116, 7298–7307 (2019).

17. Probst, D., Schwaller, P. & Reymond, J.-L. Reaction classification and yield prediction using the differential reaction fingerprint DRFP. Digit. Discov. 1, 91–97 (2022).

18. Jain, A., Pandey, N. & Roy, A. EnzFinder: a sustainable alternative to chemical synthesis. Digit. Discov. 5, 3328–3339 (2026).

19. Cai, Y. et al. Multiclassification prediction of enzymatic reactions for oxidoreductases and hydrolases using reaction fingerprints and machine learning methods. J. Chem. Inf. Model. 58, 1169–1181 (2018).

20. Qian, W. et al. A general model for predicting enzyme functions based on enzymatic reactions. J. Cheminform. 16, 38 (2024).

21. Zeng, Z., Guo, J., Jin, J. & Luo, X. CLAIRE: a contrastive learning-based predictor for EC number of chemical reactions. J. Cheminform. 17, 2 (2025).

22. Mikhael, P., Chinn, I. & Barzilay, R. CLIPZyme: reaction-conditioned virtual screening of enzymes. In Proc. 41st International Conference on Machine Learning 235, 35647–35663 (PMLR, 2024).

23. Zhao, X. et al. GMSF: a dual-path multimodal framework for enzyme function prediction via difference graph encoding and multiscale semantic fusion. J. Chem. Inf. Model. 66, 12904–12918 (2026).

24. The UniProt Consortium. UniProt: the Universal Protein Knowledgebase in 2025. Nucleic Acids Res. 53, D609–D617 (2025).

25. Heid, E., Probst, D., Green, W. H. & Madsen, G. K. H. EnzymeMap: curation, validation and data-driven prediction of enzymatic reactions. Chem. Sci. 14, 14229–14242 (2023).

26. Ganter, M., Bernard, T., Moretti, S., Stelling, J. & Pagni, M. MetaNetX.org: a website and repository for accessing, analysing and manipulating metabolic networks. Bioinformatics 29, 815–816 (2013).

27. Alcántara, R. et al. Rhea–a manually curated resource of biochemical reactions. Nucleic Acids Res. 40, D754–D760 (2012).

28. Chang, A. et al. BRENDA, the ELIXIR core data resource in 2021: new developments and updates. Nucleic Acids Res. 49, D498–D508 (2021).

29. Gillespie, M. et al. The Reactome pathway knowledgebase 2022. Nucleic Acids Res. 50, D687–D692 (2022).

30. Schneider, N., Stiefl, N. & Landrum, G. A. What’s what: the (nearly) definitive guide to reaction role assignment. J. Chem. Inf. Model. 56, 2336–2346 (2016).

31. Coley, C. W., Rogers, L., Green, W. H. & Jensen, K. F. Computer-assisted retrosynthesis based on molecular similarity. ACS Cent. Sci. 3, 1237–1245 (2017).

32. Schneider, N., Lowe, D. M., Sayle, R. A. & Landrum, G. A. Development of a novel fingerprint for chemical reactions and its application to large-scale reaction classification and similarity. J. Chem. Inf. Model. 55, 39–53 (2015).

33. Schwaller, P. et al. Mapping the space of chemical reactions using attention-based neural networks. Nat. Mach. Intell. 3, 144–152 (2021).

34. Cui, Z. et al. One-pot efficient biosynthesis of (3R)-acetoin from pyruvate by a two-enzyme cascade. Catal. Sci. Technol. 10, 7734–7744 (2020).

35. Xiao, Z. & Lu, J. R. Strategies for enhancing fermentative production of acetoin: a review. Biotechnol. Adv. 32, 492–503 (2014).

36. Blakemore, C. A. et al. Scalable, telescoped hydrogenolysis–enzymatic decarboxylation process for the asymmetric synthesis of (R)-α-heteroaryl propionic acids. Org. Process Res. Dev. 25, 421–426 (2021).

37. Ijima, Y. et al. Inversion of enantioselectivity of asymmetric biocatalytic decarboxylation by site-directed mutagenesis based on the reaction mechanism. Chem. Commun. 877–879 (2005).

38. Obata, R. & Nakasako, M. Structural basis for inverting the enantioselectivity of arylmalonate decarboxylase revealed by the structural analysis of the Gly74Cys/Cys188Ser mutant in the liganded form. Biochemistry 49, 1963–1969 (2010).

39. Weininger, D. SMILES, a chemical language and information system. 1. Introduction to methodology and encoding rules. J. Chem. Inf. Comput. Sci. 28, 31–36 (1988).

40. Rogers, D. & Hahn, M. Extended-connectivity fingerprints. J. Chem. Inf. Model. 50, 742–754 (2010).

41. Carhart, R. E., Smith, D. H. & Venkataraghavan, R. Atom pairs as molecular features in structure-activity studies: definition and applications. J. Chem. Inf. Comput. Sci. 25, 64–73 (1985).

42. Pedregosa, F. et al. Scikit-learn: machine learning in Python. J. Mach. Learn. Res. 12, 2825–2830 (2011).

43. McNemar, Q. Note on the sampling error of the difference between correlated proportions or percentages. Psychometrika 12, 153–157 (1947).

44. Fagerland, M. W., Lydersen, S. & Laake, P. The McNemar test for binary matched-pairs data: mid-p and asymptotic are better than exact conditional. BMC Med. Res. Methodol. 13, 91 (2013).

45. Halko, N., Martinsson, P.-G. & Tropp, J. A. Finding structure with randomness: probabilistic algorithms for constructing approximate matrix decompositions. SIAM Rev. 53, 217–288 (2011).

46. van der Maaten, L. & Hinton, G. Visualizing data using t-SNE. J. Mach. Learn. Res. 9, 2579–2605 (2008).

47. Heller, S. R., McNaught, A., Pletnev, I., Stein, S. & Tchekhovskoi, D. InChI, the IUPAC International Chemical Identifier. J. Cheminform. 7, 23 (2015).

