## Supplementary Information for "ReCITE-EC: Multi-view reaction retrieval and substructure learning for traceable enzyme class prediction from chemical reactions"


Yunjiang Duan[1,2,†], Yiming Shi[3,†], Yilei Han[4,5], Guoqiang Jiang[1,2], Zheng Liu[1,2] & Diannan Lu[1,*]

[1] *Department of Chemical Engineering, Tsinghua University, Beijing 100084, China.*
[2] *Key Laboratory of Industrial Biocatalysis, Ministry of Education, Tsinghua University, Beijing 100084, China.*
[3] *School of Life Sciences, Tsinghua University, Beijing 100084, China.*
[4] *Beijing University of Chemical Technology, Beijing 100029, China.*
[5] *State Key Laboratory of Green Biomanufacturing, Beijing 100029, China.*
[†] *These authors contributed equally: Yunjiang Duan, Yiming Shi.* [*] *e-mail:* ludiannan@tsinghua.edu.cn


#### Supplementary Algorithm 1 | ReCITE-EC offline training and online inference

| | |
|---|---|
| **Input** | Reference dataset $\mathcal{D} = \{(r_i, e_i)\}_{i=1}^{N}$, query reaction $q$, shortlist size $k \leq 10$, cutoffs $(k_{\text{RC}}, k_{\text{DRFP}}) = (3000, 1000)$, weights $(\alpha, C, B, \gamma) = (0.35, 10, 2, 0.15)$ |
| **Output** | Ranked list of at most $k$ tuples $\big(c, e_c^\star, t_c^\star, T_c(q), R_c(q)\big)$ over distinct third-level EC3 classes $c$ |
| **Phase 1** | **Offline template indexing and linear SVM fitting** |
| 01 | $\mathcal{T} \leftarrow \varnothing, \quad \mathcal{S} \leftarrow \varnothing, \quad \mathcal{K}_{\text{seen}} \leftarrow \varnothing$ |
| 02 | **for** $(r_i, e_i) \in \mathcal{D}$ **do** |
| 03 | $\quad \{v_{i,h}\}_{h=1}^{8} \leftarrow \text{EncodeViews}(r_i)$ $\quad \triangleright$ two-stage 45-SMARTS cofactor masking |
| 04 | $\quad$ **if** $\{v_{i,h}\}_{h=1}^{8} \neq \varnothing$ **then** $\mathcal{T} \leftarrow \mathcal{T} \cup \big\{(r_i, e_i, \{v_{i,h}\}_{h=1}^{8})\big\}$ |
| 05 | $\quad K_i \leftarrow \text{CanonicalKey}(r_i), \quad c_i \leftarrow p(e_i)$ |
| 06 | $\quad$ **if** $(K_i, c_i) \notin \mathcal{K}_{\text{seen}}$ **and** $(a_i, b_i) \leftarrow \text{MorganSideCounts}(r_i)$ succeeds **then** |
| 07 | $\quad\quad x_i \leftarrow \big[N\big(\log(1 + \lvert a_i - b_i\rvert)\big),\ \alpha\, N\big(\log(1 + a_i + b_i)\big)\big] \in \mathbb{R}^{8192}$ $\quad \triangleright$ Eq. (3) in Methods |
| 08 | $\quad\quad \mathcal{S} \leftarrow \mathcal{S} \cup \{(x_i, c_i)\}, \quad \mathcal{K}_{\text{seen}} \leftarrow \mathcal{K}_{\text{seen}} \cup \{(K_i, c_i)\}$ |
| 09 | **for** each distinct EC3 class $c$ represented in $\mathcal{S}$ **do** |
| 10 | $\quad (w_c, \beta_c) \leftarrow \arg\min_{w,\beta}\ \frac{1}{2}\big(\lVert w\rVert_2^2 + \beta^2\big) + C \sum_{(x_i, c_i) \in \mathcal{S}} \big[\max\big(0,\ 1 - y_{ic}(w^{\mathsf{T}} x_i + \beta)\big)\big]^2$ $\quad \triangleright$ LinearSVC[1], $y_{ic} \in \{\pm 1\}$, Eq. (4) |
| **Phase 2** | **Online multi-view retrieval and bounded reranking for query** $q$ |
| 11 | $\{u_h\}_{h=1}^{8} \leftarrow \text{EncodeViews}(q);$ $\quad$ **if** $\{u_h\}_{h=1}^{8} = \varnothing$ **then return** $\varnothing$ |
| 12 | **if** exhaustive mode **then** $\mathcal{L} \leftarrow \mathcal{T}$ **else** $\mathcal{L} \leftarrow \text{TopK}_{\text{cos}}(u_2, \mathcal{T}, k_{\text{RC}}) \cup \text{TopK}_{\text{Tan}}(u_1, \mathcal{T}, k_{\text{DRFP}})$ |
| 13 | **for** $t = (r_t, e_t, \{v_{t,h}\}_{h=1}^{8}) \in \mathcal{L}$ **do** |
| 14 | $\quad s_h(q,t) \leftarrow \frac{\lVert u_h \wedge v_{t,h}\rVert_1}{\lVert u_h \vee v_{t,h}\rVert_1}\ (h = 1, \ldots, 5); \quad s_h(q,t) \leftarrow \frac{1}{1 + \lVert u_h - v_{t,h}\rVert_1}\ (h = 6, 7, 8)$ $\quad \triangleright$ Eq. (1) in Methods |
| 15 | $\quad a(q,t) \leftarrow \frac{1}{8} \sum_{h=1}^{8} s_h(q,t)$ |
| 16 | $\mathcal{E}_{\text{sup}} \leftarrow \{e_t : t \in \mathcal{L}\}$ $\quad \triangleright$ in exhaustive mode, retain only $e$ with $\max_{t:\, e_t = e} a(q,t) > 0$ |
| 17 | **for** $e \in \mathcal{E}_{\text{sup}}$ **do** $t_e^\star \leftarrow \arg\max_{t \in \mathcal{L}:\, e_t = e} a(q,t), \quad \tilde{A}_e(q) \leftarrow a(q, t_e^\star) + r(q,e)$ $\quad \triangleright$ Eq. (2) in Methods |
| 18 | $\mathcal{C}_{\text{sup}} \leftarrow \{p(e) : e \in \mathcal{E}_{\text{sup}}\}$ |
| 19 | **for** $c \in \mathcal{C}_{\text{sup}}$ **do** |
| 20 | $\quad e_c^\star \leftarrow \arg\max_{e \in \mathcal{E}_{\text{sup}}:\, p(e) = c} \tilde{A}_e(q), \quad T_c(q) \leftarrow \tilde{A}_{e_c^\star}(q), \quad t_c^\star \leftarrow t_{e_c^\star}^\star$ |
| 21 | $\quad$ **if** $(a_q, b_q) \leftarrow \text{MorganSideCounts}(q)$ succeeds **then** |
| 22 | $\quad\quad x_q \leftarrow \big[N\big(\log(1 + \lvert a_q - b_q\rvert)\big),\ \alpha\, N\big(\log(1 + a_q + b_q)\big)\big]$ |
| 23 | $\quad\quad m_c(q) \leftarrow w_c^{\mathsf{T}} x_q + \beta_c$ (or $-B$ if $c$ untrained), $\quad \delta_c(q) \leftarrow \gamma\, \text{clip}\big(m_c(q), -B, B\big)$ $\quad \triangleright$ Eq. (5) in Methods |
| 24 | $\quad$ **else** $\delta_c(q) \leftarrow 0$ |
| 25 | $\quad R_c(q) \leftarrow T_c(q) + \delta_c(q)$ |
| 26 | Sort $c \in \mathcal{C}_{\text{sup}}$ in stable descending order of $R_c(q)$ and **return** top $\min\big(k, \lvert\mathcal{C}_{\text{sup}}\rvert\big)$ tuples $\big(c, e_c^\star, t_c^\star, T_c(q), R_c(q)\big)$ |

Supplementary Algorithm 1 formalizes offline indexing and classifier fitting (lines 01–10) alongside online query inference (lines 11–26). For any native label $e$, $p(e)$ extracts its three-field EC3 prefix, and $y_{ic} = +1$ if $c_i = c$ and $-1$ otherwise. EncodeViews$(\cdot)$ computes five binary descriptors ($h = 1$: 2,048-bit radius-3 DRFP[2]; $h = 2$: 2,048-bit radius-2 masked reaction-center Morgan fingerprint[3]; $h = 3$: 2,048-bit radius-2 masked substrate Morgan fingerprint[3]; $h = 4$: 170-bit gain/loss vector across 85 RDKit functional groups; $h = 5$: 2,048-bit absolute atom-pair fingerprint difference[4]) and three continuous difference descriptors ($h = 6$: 20-dimensional formed and broken bond counts across ten element-pair classes; $h = 7$: 7-dimensional product-minus-reactant physicochemical property shifts; $h = 8$: 8-dimensional net elemental count changes), returning $\varnothing$ if molecular parsing fails. CanonicalKey$(\cdot)$ strips atom-mapping indices and sorts canonical molecule SMILES strings within each side and lexicographically across sides; MorganSideCounts$(\cdot)$ sums 4,096-bin radius-2 chiral Morgan counts across molecules on each side; and $N(\cdot)$ denotes unit $L_2$ normalization leaving zero vectors unchanged. In line 14, binary Tanimoto similarity is set to zero when both vectors vanish. $\text{TopK}_{\text{cos}}$ and $\text{TopK}_{\text{Tan}}$ retrieve the ordered union of nearest neighbors by reaction-center cosine similarity and masked DRFP Tanimoto similarity, respectively, whereas exhaustive mode scores all templates in $\mathcal{T}$ on ECREACT-5419. $r(q, e) \in \{0, 0.05\}$ denotes the conservative isomerase term defined in Methods, $\text{clip}(z, -B, B) = \min(B, \max(-B, z))$, and ties in $\arg\max$ retain the first encountered entry in stable index order.

### Supplementary Table 1 | Integrated dataset composition and benchmark partitions

#### a. Retained reaction–EC4 records by public repository

| Database resource | Retained reaction–EC4 pairs | Share of integrated union (%) |
| --- | ---: | ---: |
| ECREACT[5] | 54,639 | 41.91 |
| CARE[6] | 51,222 | 39.29 |
| EnzymeMap[7] | 28,608 | 21.94 |
| MetaNetX[8] | 22,057 | 16.92 |
| Rhea[9] | 5,867 | 4.50 |
| BRENDA[10] | 2,670 | 2.05 |
| Reactome[11] | 314 | 0.24 |
| **Integrated union (deduplicated)** | **130,369** | **100.00** |

Reaction–EC4 pairs shared across repositories are counted once in each contributing source and once in the deduplicated integrated union, which spans 108,906 unique canonical reaction strings including 97,319 singly annotated complete EC4 reactions.

#### b. Benchmark splits and direction-independent deduplication check

| Benchmark | Training rows | Valid templates | SVM samples | EC3 classes | Test queries | Non-overlap Acc@1 (%) |
| --- | ---: | ---: | ---: | ---: | ---: | ---: |
| Integrated-5000 | 92,319 | 92,319 | 91,832 | 282 | 5,000 | 94.18 (4,645/4,932) |
| ECREACT-5419[12] | 45,209 | 45,205 | 45,123 | 300 | 5,419 | 95.02 (5,130/5,399) |
| CARE[6] | 61,373 | 61,373 | 41,791 | 245 | 393 | 82.85 (256/309) |

ECREACT-5419 adopts the BEC-Pred benchmark partition[12] after removing verbatim training duplicates from the test set, and CARE follows the official task 2 easy split[6]. SVM samples count deduplicated direction-independent reaction-key and EC3 pairs; EC3 classes count distinct third-level template sub-subclasses including official placeholders. The final column reports post hoc top-1 EC3 accuracy without refitting after excluding 68, 20, and 84 test queries on Integrated-5000, ECREACT-5419, and CARE, respectively, whose canonical reactants and products matched a training record in either reaction direction; on the same filtered subsets, baseline accuracies were 87.85% (CREEP), 84.02% (BEC-Pred), 82.18% (masked DRFP), 74.86% (CLIPZyme), and 69.51% (DeepSeek-V4.1-Flash) on Integrated-5000 ($n = 4,932$); 93.59% (BEC-Pred), 84.16% (masked DRFP), 74.24% (CREEP), and 51.49% (CLIPZyme) on ECREACT-5419 ($n = 5,399$); and 83.50% (CREEP), 75.73% (CLIPZyme), 66.67% (BEC-Pred), and 63.75% (masked DRFP) on CARE ($n = 309$).

### Supplementary Table 2 | Top-$k$ candidate coverage and class-balanced macro-recall

| Benchmark | Ranking unit | $n$ | Top-1 | Top-3 | Top-5 | Top-10 | Test EC3 classes (0-hit) | Macro-recall (%) |
| --- | --- | ---: | ---: | ---: | ---: | ---: | ---: | ---: |
| Integrated-5000 | Distinct EC3 | 5,000 | 4,708 | 4,903 | 4,936 | 4,965 | 198 (20) | 81.84 |
| Integrated-5000 | Native entry | 5,000 | 4,708 | 4,807 | 4,838 | 4,864 | 198 (20) | 81.84 |
| ECREACT-5419 | Either | 5,419 | 5,150 | 5,301 | 5,329 | 5,364 | 196 (39) | 70.73 |
| CARE | Distinct EC3 | 393 | 338 | 383 | 392 | 393 | 159 (18) | 83.23 |
| CARE | Native entry | 393 | 338 | 358 | 363 | 373 | 159 (18) | 83.23 |

Top-$k$ columns report counts of correctly recovered test queries. Native-entry ranking truncates unmerged native labels before mapping to EC3, allowing sibling EC4 entries from the same sub-subclass to occupy multiple candidate slots; distinct-EC3 ranking is plotted in Fig. 3b. Macro-recall weights all represented test EC3 classes equally, with the number of classes receiving zero top-1 hits listed in parentheses.

### Supplementary Table 3 | Tenfold cross-validation ablations on 97,319 singly annotated reactions

#### a. Single-view scoring and leave-one-out view omission

| Chemical similarity view | Single-view hits | Mean ± s.d. (%) | Hits when omitted | Gains vs. full | Losses vs. full |
| --- | ---: | ---: | ---: | ---: | ---: |
| Atom pairs | 93,020 | $95.58 \pm 0.20$ | 93,139 | 158 | 269 |
| DRFP | 91,872 | $94.40 \pm 0.28$ | 93,173 | 186 | 263 |
| Functional groups | 91,711 | $94.24 \pm 0.25$ | 93,240 | 210 | 220 |
| Substrates | 91,690 | $94.22 \pm 0.20$ | 93,214 | 181 | 217 |
| Reaction center | 91,556 | $94.08 \pm 0.21$ | 93,253 | 179 | 176 |
| Elemental counts | 91,487 | $94.01 \pm 0.23$ | 93,202 | 154 | 202 |
| Physicochemical properties | 91,212 | $93.72 \pm 0.25$ | 93,219 | 186 | 217 |
| Bond types | 90,328 | $92.82 \pm 0.24$ | 93,249 | 209 | 210 |

The complete eight-view ReCITE-EC model recovered 93,250 of 97,319 EC3 labels ($95.82\% \pm 0.18\%$). Dual-channel candidate retrieval and linear SVM reranking were kept active across all single-view and leave-one-out variants. Gains and losses count queries that turned correct or incorrect upon omitting the specified view relative to the complete model.

#### b. Retrieval-channel and scoring-branch ablations

| Configuration | All queries ($n = 97,319$) | Mean ± s.d. (%) | Non-overlap ($n = 96,167$) | Non-overlap Acc@1 (%) |
| --- | ---: | ---: | ---: | ---: |
| Complete ReCITE-EC | 93,250 | $95.82 \pm 0.18$ | 92,214 | 95.89 |
| RC retrieval only | 93,183 | $95.75 \pm 0.17$ | 92,147 | 95.82 |
| DRFP retrieval only | 92,890 | $95.45 \pm 0.19$ | 91,862 | 95.52 |
| Global linear SVM only | 92,102 | $94.64 \pm 0.21$ | 91,122 | 94.75 |
| Template scoring only | 91,207 | $93.72 \pm 0.24$ | 90,171 | 93.77 |

Non-overlap evaluation excludes 1,136 queries whose canonical reactants and products matched a record in their training fold in either reaction direction, together with 16 queries with failed supervised encoding ($n = 96,167$).

##### Supplementary Table 4 | Out-of-distribution structured holdouts and input stability checks

| Holdout regime | Templates | Test queries | EC3 covered | ReCITE-EC top-1 | Masked DRFP top-1 |
| --- | ---: | ---: | ---: | ---: | ---: |
| Random reaction holdout | 92,319 | 5,000 | 5,000 | 4,706 (94.12%) | 4,146 (82.92%) |
| Entire EC4 entry holdout | 87,899 | 4,000 | 4,000 | 1,926 (48.15%) | 1,197 (29.93%) |
| Entire EC3 class holdout | 81,510 | 3,000 | 0 | 0 (0.00%) | 0 (0.00%) |
| Component-set holdout | 77,855 | 9,732 | 9,732 | 9,246 (95.01%) | 8,098 (83.21%) |
| Rhea database holdout[9] | 92,293 | 5,026 | 5,024 | 4,782 (95.15%) | 4,178 (83.13%) |

EC3 covered counts test queries whose ground-truth EC3 class occurs in the corresponding training library. Across three independent random seeds, namely 42, 7, and 2026, for the 5,000-query random reaction holdout, ReCITE-EC recovered 4,706 (94.12%), 4,703 (94.06%), and 4,691 (93.82%) EC3 labels; at seed 42, among 144 singleton queries whose target EC4 appeared only once in training, ReCITE-EC recovered 120 EC3 and 51 EC4 labels. On a fixed 1,000-query stability subset where baseline predictions recovered 937 EC3 and 634 EC4 labels, SMILES randomization preserved 1,000/1,000 EC3 and EC4 agreement, component reordering preserved 994/1,000 EC3 (936 correct) and 917/1,000 EC4 agreement, and reaction reversal preserved 955/1,000 EC3 (921 correct) and 510/1,000 EC4 agreement.

##### Supplementary Table 5 | Threshold performance and grouped cross-validation stability for enzymatic-versus-organic reaction discrimination

| Evaluation regime | TP | FP | FN | TN | Precision (%) | Recall (%) | Accuracy (%) | $F_1$ |
| --- | ---: | ---: | ---: | ---: | ---: | ---: | ---: | ---: |
| $F_1$-optimal operating cutoff ($\tau = 0.55$) | 4,516 | 233 | 484 | 49,781 | 95.09 | 90.32 | 98.70 | 0.9265 |
| Feasibility lower reference ($\tau = 0.30$) | 4,983 | 9,825 | 17 | 40,189 | 33.65 | 99.66 | 82.11 | 0.5031 |
| Grouped 5-fold CV at fold-selected cutoffs (20 repetitions, out-of-fold mean $\pm$ s.d.) | — | — | — | — | $94.31 \pm 0.38$ | $90.73 \pm 0.33$ | $98.66 \pm 0.01$ | $0.9248 \pm 0.0005$ |

Positive enzymatic queries ($n = 5,000$) were taken from the held-out Integrated-5000 test set, and negative organic reaction queries ($n = 50,014$) were drawn from the 50,016-reaction USPTO-50K retrosynthesis dataset[13,14] after excluding 2 reactions whose canonicalized reactants and products matched Integrated-5000 training records ($N = 55,014$ total). Across all distinct observed unadjusted template support scores $T_c(q)$ of the top-ranked class, ROC AUC was $0.9954$ and average precision was $0.9740$. Across 20 repetitions of fivefold cross-validation grouped by canonical reaction string with model scores held fixed, out-of-fold $F_1$ spanned $0.9235$ to $0.9256$.

#### Supplementary References


1. Pedregosa, F. et al. Scikit-learn: machine learning in Python. *J. Mach. Learn. Res.* **12**, 2825–2830 (2011).
2. Probst, D., Schwaller, P. & Reymond, J.-L. Reaction classification and yield prediction using the differential reaction fingerprint DRFP. *Digit. Discov.* **1**, 91–97 (2022).
3. Rogers, D. & Hahn, M. Extended-connectivity fingerprints. *J. Chem. Inf. Model.* **50**, 742–754 (2010).
4. Carhart, R. E., Smith, D. H. & Venkataraghavan, R. Atom pairs as molecular features in structure-activity studies: definition and applications. *J. Chem. Inf. Comput. Sci.* **25**, 64–73 (1985).
5. Probst, D. et al. Biocatalysed synthesis planning using data-driven learning. *Nat. Commun.* **13**, 964 (2022).
6. Yang, J. et al. CARE: a benchmark suite for the classification and retrieval of enzymes. In *Advances in Neural Information Processing Systems* **37**, 3094–3121 (2024).
7. Heid, E., Probst, D., Green, W. H. & Madsen, G. K. H. EnzymeMap: curation, validation and data-driven prediction of enzymatic reactions. *Chem. Sci.* **14**, 14229–14242 (2023).
8. Ganter, M., Bernard, T., Moretti, S., Stelling, J. & Pagni, M. MetaNetX.org: a website and repository for accessing, analysing and manipulating metabolic networks. *Bioinformatics* **29**, 815–816 (2013).
9. Alcántara, R. et al. Rhea–a manually curated resource of biochemical reactions. *Nucleic Acids Res.* **40**, D754–D760 (2012).
10. Chang, A. et al. BRENDA, the ELIXIR core data resource in 2021: new developments and updates. *Nucleic Acids Res.* **49**, D498–D508 (2021).
11. Gillespie, M. et al. The Reactome pathway knowledgebase 2022. *Nucleic Acids Res.* **50**, D687–D692 (2022).
12. Qian, W. et al. A general model for predicting enzyme functions based on enzymatic reactions. *J. Cheminform.* **16**, 38 (2024).
13. Schneider, N., Stiefl, N. & Landrum, G. A. What’s what: the (nearly) definitive guide to reaction role assignment. *J. Chem. Inf. Model.* **56**, 2336–2346 (2016).
14. Coley, C. W., Rogers, L., Green, W. H. & Jensen, K. F. Computer-assisted retrosynthesis based on molecular similarity. *ACS Cent. Sci.* **3**, 1237–1245 (2017).
